# Human SNORA55 forms multiple interactions with precursor rRNA to support its site-specific pseudouridylation and efficient processing

**DOI:** 10.64898/2026.12.15.774108

**Authors:** Dylan Moulis, Amandine Ketele, Tamás Kiss, Beáta E. Jády

## Abstract

The major function of H/ACA small nucleolar RNPs (snoRNPs) is site-specific post-transcriptional pseudouridylation of the precursor rRNA (pre-rRNA). Each H/ACA snoRNP is composed of a specific guide RNA and four common snoRNP proteins including the pseudouridine synthase dyskerin. The 5’- and/or 3’-terminal hairpins of H/ACA snoRNAs carry internal pseudouridylation guide loops forming bipartite helices with rRNA target sequences to position the selected substrate uridine at the catalytic center of dyskerin. Human SNORA55 is a canonical H/ACA pseudouridylation guide snoRNA that recently has been identified as a driver of human prostate cancer progression via an unknown mechanism. In this study, *in vivo* RNA crosslinking, genetic depletion and rescue experiments demonstrate that the 5’- and 3’-terminal pseudouridylation guide loops of SNORA55, besides directing pseudouridylation of the 18S rRNA at U36 and U681, respectively, form additional pseudouridylation-independent base-pairing interactions with nascent 18S, 5.8S and 28S rRNA sequences in the newly synthesized pre-rRNA in order to promote ribosome production, global protein synthesis and cell growth. Demonstration that canonical pseudouridylation guide loops of SNORA55 promote human ribosome biogenesis through unorthodox base-pairing supports the notion that interacting snoRNPs also contribute to the folding of the pre-rRNA.

**GRAPHICAL ABSTRACT:** 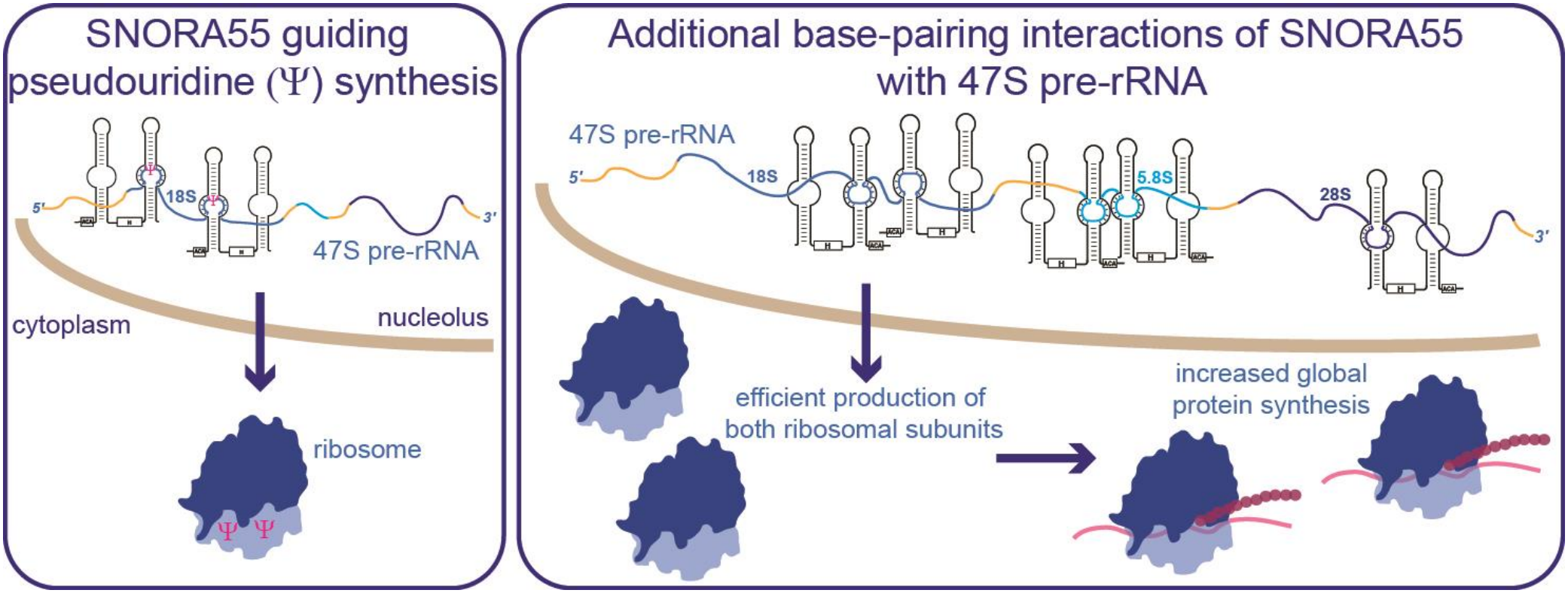

## INTRODUCTION

Biogenesis of human cytoplasmic ribosomes is a complex process which includes the synthesis, post-transcriptional modification, nucleolytic processing and packaging of rRNAs into ribosomal subunits (1). The nucleolar RNA polymerase I synthesizes the long 47S precursor rRNA (pre-rRNA) encompassing the nascent 18S, 5.8S and 28S rRNAs which are flanked and separated by long external (ETS) and internal (ITS) transcribed spacer sequences. Shortly after or already during synthesis, the nascent 18S, 5.8S and 28S sequences undergo extensive site-specific covalent modifications: 112 selected ribonucleotides are 2’-*O*-ribose-methylated, and 108 uridines are converted into pseudouridine (Ψ) (2). Mature-sized rRNAs are processed from the pre-rRNA by an ordered series of endo- and exonucleolytic cleavages through production and transient accumulation of various pre-rRNA processing intermediates (3,4). The maturing 18S, 5.8S and 28S rRNAs, together with the independently synthesized 5S rRNA, are packaged with ∼80 ribosomal proteins into small 40S (18S rRNA) and large 60S (5.8S and 28S rRNAs) ribosomal subunits (5).

Ribosome biogenesis is assisted by hundreds of small nucleolar ribonucleoproteins (snoRNPs). Site-specific 2’-*O*-methylation and pseudouridylation of pre-rRNA are mediated by box C/D and H/ACA snoRNPs, each composed of a specific box C/D 2’-*O*-methylation or a box H/ACA pseudouridylation guide snoRNA and four associated C/D or H/ACA snoRNP proteins, including the 2’-*O*-methyltransferase (fibrillarin) and pseudouridine synthase (dyskerin) enzymes (6,7). The guide snoRNAs carry sequence-specific target recognition (antisense) sequences which base-pair to complementary pre-rRNA sequences to position the selected ribosomal target nucleotides at the catalytic center of the snoRNA-associated enzymes (8,9). The box H/ACA pseudouridylation guide snoRNAs fold into characteristic “hairpin-hinge-hairpin-tail” two-dimensional structures in which the single-stranded hinge and tail sequences carry the conserved H (AnAnnA) and ACA box motifs, respectively (10–12) (Fig. 1A). The bipartite target recognition sequences of H/ACA guide snoRNAs occupy the raising and descending strands of internal pseudouridylation guide loops located in their 5’- and/or 3’-terminal hairpins. Upon base-pairing with rRNA sequences, the antisense sequences and the selected ribosomal nucleotides form two short helices separated by two unpaired ribosomal nucleotides (5’-UN-3’) in which the first nucleotide is always a uridine that is converted into Ψ (13). The helices formed by the upstream and downstream antisense sequences and the complementary ribosomal sequences are frequently asymmetric in length but, together, they are generally composed of at least 10 base pairs, guaranteeing faithful target selection in the pre-rRNA.

**Fig. 1.**
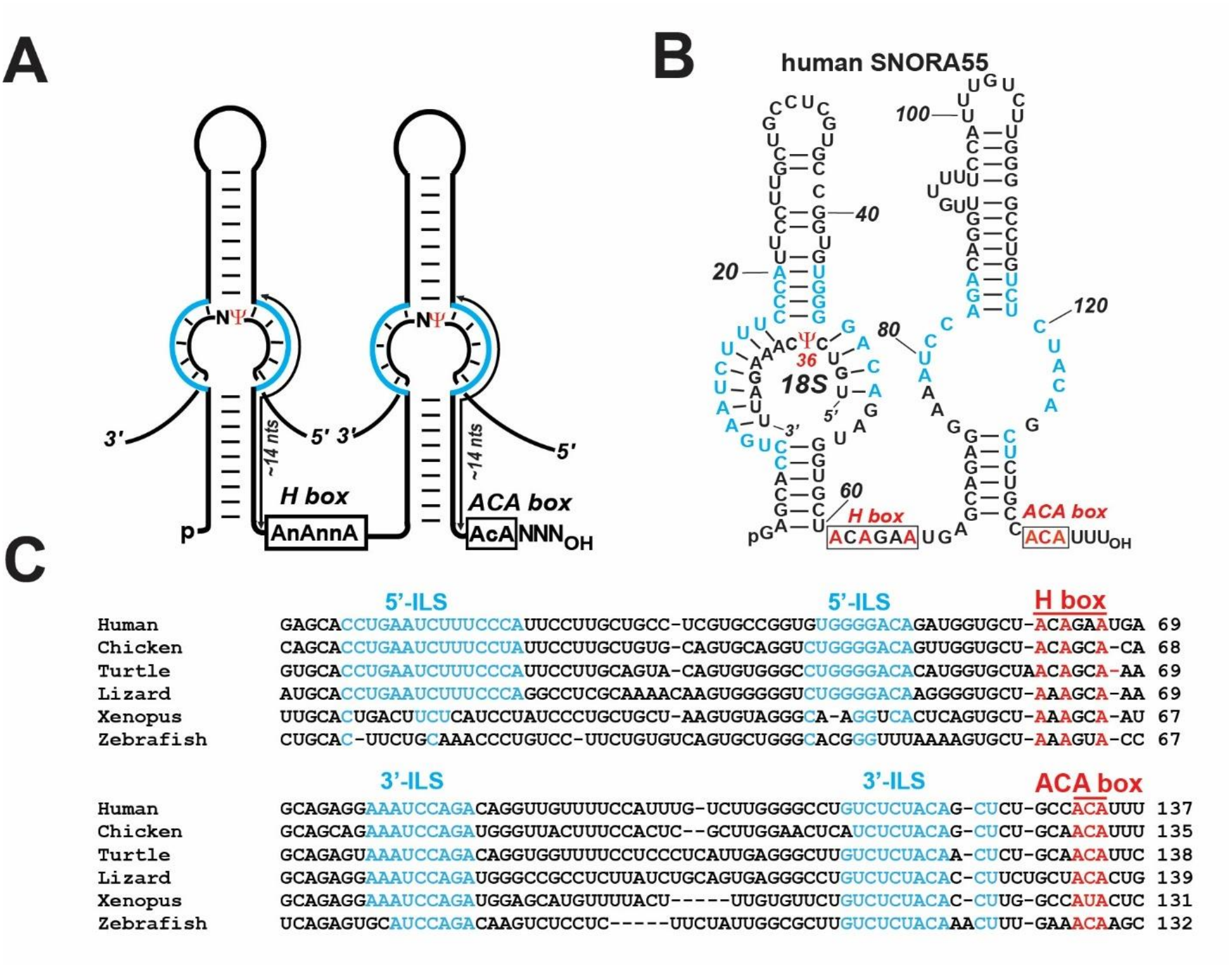
Predicted structure and function of human SNORA55. **(A)** Consensus structure of vertebrate box H/ACA pseudouridylation guide snoRNAs. The consensus H and ACA box sequences are shown. The invariant nucleotides are in capitals. The target recognition (antisense) sequences in the pseudouridylation guide loops are highlighted in blue. The complementary target RNA sequences form bipartite helices with the raising and descending antisense sequences. The selected substrate uridine (Ψ) is separated from the H or ACA box by about 14 snoRNA nucleotides. **(B)** A predicted secondary structure of human SNORA55. Evolutionarily conserved nucleotides participating in internal loop formation in the 5’- and 3’-terminal hairpins are in blue. Predicted selection of 18S rRNA sequences for pseudouridylation of U36 is shown. **(C)** Evolutionary conservation of vertebrate SNORA55 RNAs. SNORA55 sequences obtained from the indicated species have been aligned to maximum similarity. Conserved nucleotides in the H and ACA boxes and the internal loop structures of the 5’- and 3’-terminal hairpins are highlighted in red and blue, respectively.

Although most ribosomal pseudouridines and 2’-*O*-methyl groups are individually dispensable for cell survival, clusters of modified nucleotides in the functionally important rRNA regions are essential for correct ribosome function and proper cell growth (14–17). Likewise, compromising global rRNA pseudouridylation interferes with proper tRNA recruitment to the ribosomal decoding center and affects translational fidelity (18), and misplaced 2’-*O*-methyl groups may interfere with correct ribosome biogenesis and function, demonstrating the importance of correct rRNA modification (19–21).

Instead of directing rRNA modification, a few snoRNAs promote nucleolytic processing and accumulation of mature-sized rRNAs. Yeast and vertebrate U3 and U14, and vertebrate U22 box C/D snoRNAs are required for 18S rRNA processing and cell viability (22–25). Vertebrate U8 box C/D snoRNA is essential for production of both 5.8S and 28S rRNAs (26). Thus far, only two yeast H/ACA snoRNAs, snR30 (U17 in vertebrates) and snR10, have been demonstrated to function in pre-rRNA processing. While snR30 is crucial for 18S rRNA production and cell survival (27,28), depletion of snR10 only slightly impairs pre-rRNA processing and cell growth (29). Transient base-pairing of internal 18S rRNA sequences with bipartite target recognition elements of snR30 is fundamental to 18S rRNA processing and cell survival (30,31). snR30 acts as an RNA chaperone stabilizing an intermediate conformation of the pre-rRNA and coordinating the recruitment of assembly factors and ribosomal proteins necessary for the subsequent nucleolytic processing steps and production of the small ribosomal subunit (32,33). The yeast snR10 snoRNA also supports biogenesis of the small ribosomal subunit through direct base-pairing between a single-stranded region of its 5’-terminal hairpin and the pre-RNA while its 3’-terminal pseudouridylation guide loop directs synthesis of Ψ2923 in the 25S rRNA (32,34).

Human SNORA55 is considered as a canonical pseudouridylation guide snoRNA that is predicted to guide the synthesis of the Ψ36 residue in 18S rRNA with the help of its 5’-terminal pseudouridylation guide loop (35,36) (Fig. 1B). However, more recently, SNORA55 has been identified as a driver of prostate cancer progression, although the cancer stimulatory mechanism of SNORA55 remained conjectural (37). In this study, genetic depletion and rescue studies demonstrated that SNORA55 directed pseudouridylation of the 18S rRNA at Ψ36 and Ψ681. *In vivo* RNA crosslinking experiments followed by SNORA55 mutational analysis confirmed that the two pseudouridylation guide loops of SNORA55, besides forming canonical pseudouridylation guide interactions positioning 18S/U36 and 18S/U681 for pseudouridylation, also participate in formation of pseudouridylation-independent non-cognate interactions with nascent 18S, 5.8 and 28S rRNA sequences in order to support efficient ribosome production. Thus, through stimulation of efficient ribosome biogenesis, SNORA55 can increase the global translational activity of the cell, providing an explanation for the elevated SNORA55 accumulation associated with prostate cancer progression (37). Finally, demonstration that the pseudouridylation guide loops of an H/ACA snoRNA can participate in pre-rRNA maturation besides directing pseudouridylation raises the intriguing possibility that modification guide snoRNAs might play a more complex role in ribosome biogenesis than believed before.

## RESULTS

### Both hairpins of human SNORA55 carry putative pseudouridylation guide loops

Human SNORA55 is a box H/ACA snoRNA that folds into the characteristic “hairpin-hinge-hairpin-tail” structure of pseudouridylation guide snoRNAs (Fig. 1A). Both terminal hairpins of SNORA55 carry predicted internal loops which could function as pseudouridylation guide loops. The 5’-terminal loop of SNORA55 was proposed to direct pseudouridylation of the human 18S rRNA at U36 (36), although its target recognition sequences are not conserved in *Xenopus* and zebrafish SNORA55 (Fig. 1B and 1C). Function of the internal loop located in the 3’-terminal hairpin of SNORA55 remains uncertain, contrary to its strong conservation in vertebrates.

Human SNORA55 is an intron-encoded snoRNA that is processed from the 7^th^ intron of the poly(A) binding protein cytoplasmic 4 (PABPC4) pre-mRNA (35) (Fig. 2A). To facilitate the functional analysis of SNORA55, the single copy of *SNORA55* gene was excised from the haploid genome of human HAP1 cells by CRISP-Cas9 genome editing. PCR analysis of genomic DNAs extracted from CRISPR-Cas9 treated HAP1 cells using primers F1 and R1 identified SNORA55-KO1 featuring the expected genomic deletion (hg38: chr1:39,567,318-39,567,469) and another mutant cell line, SNORA55-KO2, carrying an extended deletion of the SNORA55 locus (hg38:chr1:39,567,318-39,567,625) (Fig. 2B). RT-PCR analysis performed with exon 7- and 8-specific primers (F1 and R2) demonstrated that in SNORA55-KO1 and SNORA55-KO2 cells, the PABPC4 pre-mRNA was correctly spliced and mature PABPC4 mRNA accumulated efficiently (Fig. 2C). Disruption of SNORA55 accumulation in SNORA55-KO1 and SNORA55-KO2 cells was confirmed by RNase A/T1 protection analysis performed with a sequence-specific antisense RNA probe (Fig. 2D). Finally, to exclude non-specific side effects potentially caused by undesired CRISP-Cas9 off target activities, SNORA55 accumulation was restored (SNORA55-RST) in SNORA55-KO2 cells by using the pIRESpuro/GL expression plasmid (38,39) (Fig. 2A), and SNORA55 expression was verified by RNase mapping (Fig. 2D, lane 4).

**Fig. 2.**
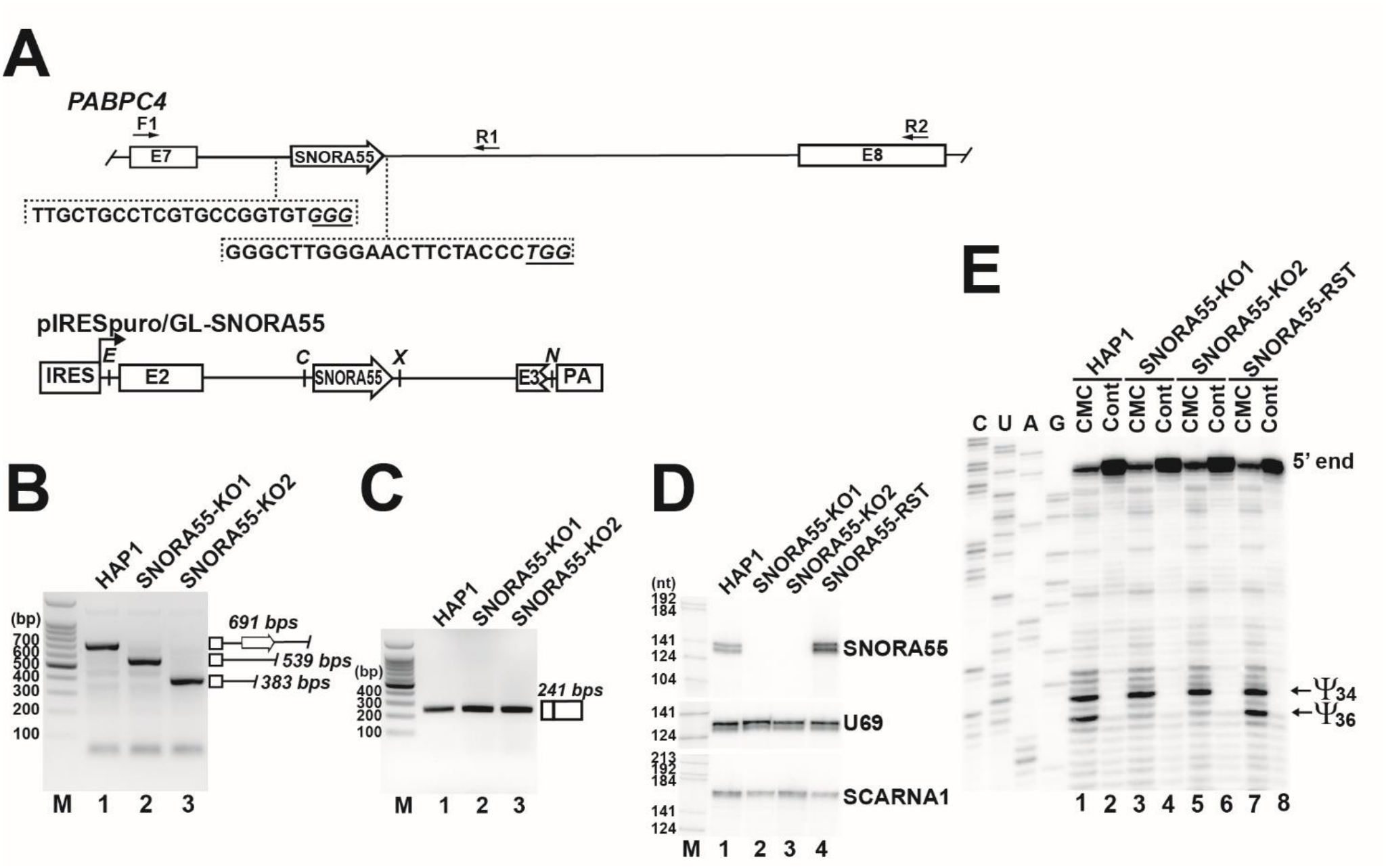
Knock-out of SNORA55 gene in HAP1 cells. **(A)** A strategy for CRISPR/Cas9-mediated deletion of human *SNORA55* gene in HAP1 cells. Schematic structure of a *PABC4* gene fragment encompassing exons 7 and 8 (E7, E8) and the intronic *SNORA55* gene is indicated. Positions of the forward (F1) and reverse (R1 and R2) primers used for genomic and RT-PCR are shown. Genomic sequences targeted by sgRNAs are presented in sense orientation. The PAM sequences are underlined. Schematic structure of the pIRESpuro2/GL/SNORA55 expression construct used for restoration of SNORA55 accumulation is shown. The coding region of the human *SNORA55* gene was inserted into the second intron of a truncated β-globin gene (E2–E3) placed under the control of an internal ribosomal entry site (IRES) of the pIRESpuro2 expression plasmid. The polyadenylation signal (PA) and the relevant restriction sites are indicated (*E*, EcoRI; *C*, ClaI; *X*, XhoI; *N*, NotI). The resulting pIRESpuro/GL-SNORA55 plasmid was stably transfected into SNORA55-KO2 cells. **(B)** PCR analysis of genomic DNAs extracted from *SNORA55* knockout (SNORA55-KO) and parental HAP1 cells. The F1 and R1 primer-dependent amplified DNA fragments were analyzed on a 2% agarose gel. Lane M, DNA size markers in base pairs. Schematic structures and expected lengths of the amplified DNA fragments are shown on the right. **(C)** Accumulation of spliced PABPC4 mRNA in HAP1 and SNORA55-KO cells. PABC4 mRNA expression was monitored by RT-PCR. Structure and expected length of the amplified PABPC4 cDNA fragments using primers F1 and R2 are shown. **(D)** SNORA55 accumulation. RNAs isolated from HAP1, SNORA55-KO and SNORA55-RST cells were tested by RNase A/T1 protection assay. The protected RNA fragments were migrated on a 6% sequencing gel. RNA quality was verified by mapping of U69 (middle panel) and SCARNA1 (lower panel). Lane M, single-stranded DNA size markers in nucleotides. The protected probe RNA doublets obtained upon mappings of human SNORA55 and U69 represent RNase A/T1 digestion artifacts. **(E)** Depletion of SNORA55 abolishes Ψ36 formation in the 18S rRNA. Mapping of 18S rRNA pseudouridylation in HAP1, SNORA55-KO and SNORA55-RST cells. Ψs covalently modified by CMC were detected by primer extension analysis. Lanes A, G, C, and U represent dideoxy sequencing reactions performed on 18S ribosomal DNA. Lanes Cont, primer extension reactions performed with non-treated RNAs. RT stop signals indicating the presence of Ψ34 and Ψ36 residues are shown on the right.

To test the pseudouridylation state of 18S rRNA at U36 previously proposed to be guided by both SNORA55 and U69 (13,35,36), cellular RNAs obtained from control, SNORA55-KO1, SNORA55-KO2 and SNORA55-RST HAP1 cells were treated with *N*-Cyclohexyl-*N′*-(2-morpholinoethyl)carbodiimide methyl-*p*-toluenesulfonate (CMC) that forms a specific and irreversible interaction with Ψ (40). Since covalently bound CMC arrests AMV RT one nucleotide before the modified Ψ, pseudouridylation of U36 was monitored by primer extension analysis (Fig. 2E). Pseudouridylation of U36 was apparent in 18S rRNAs obtained from HAP1 control and SNORA55-RST cells accumulating SNORA55 (Fig. 2E, lanes 1 and 7), but no Ψ36 formation was detected in SNORA55-KO1 and SNORA55-KO2 cells (lanes 3 and 5), demonstrating that SNORA55 is required for 18S pseudouridylation at U36. As expected, pseudouridylation of U34 that is directed by SNORA50 was not affected in any of the tested cell lines (41). Although RNase protection assay demonstrated the presence of U69 snoRNA in all cell lines (Fig. 2D, middle panel), pseudouridylation of U36 couldn’t be rescued by U69 in absence of SNORA55. We concluded that the 5’-terminal hairpin loop of human SNORA55 and not U69 directs pseudouridylation of U36 in the 18S rRNA in HAP1 cells. Similarly to the U100 scaRNP that had been speciously implicated in pseudouridylation of the U6 snRNA at U9 (42), U69 may be another H/ACA RNP that cannot pseudouridylate its predicted target nucleotide for a yet unknown but likely structural reason.

### Cytoplasmic protein synthesis and ribosome production are compromised in cells lacking SNORA55

Since SNORA55 was identified as a driver of prostate cancer progression (37), we investigated the physiological consequences of SNORA55 depletion. We found that both SNORA55-deleted cell lines, SNORA55-KO1 and SNORA55-KO2, showed reduced growth with a doubling time of 1.062 and 0.991 days, respectively, compared to the 0.770 and 0.777 days of control HAP1 and SNORA55-RST cells (Fig. 3A). To monitor nascent protein synthesis, a methionine analog, Click-IT homopropargylglycine (HPG), was administrated to exponentially growing wild-type and SNORA55-depleted HAP1 cells. After one hour of growth, cells were harvested, fixed and permeabilized. The protein-incorporated HPG was linked to azide-containing fluorescent Alexa Fluor 488 dye, and cellular fluorescence, indicating the level of nascent protein synthesis, was measured *in situ* with a fluorescence-activated cell sorting machine (Fig. 3B, upper panel). The measured cellular fluorescence of intact individual cells (P1 population) is represented on the histogram for HAP1, SNORA55-KO1, SNORA55-KO2 and SNORA55-RST cells. Median values of measured cellular fluorescence showed about 30% reduction of global translational activity in SNORA55-KO1 and SNORA55-KO2 cells (Fig. 3B, lower panel). However, rescue of SNORA55 accumulation in SNORA55-KO2 cells restored the global translational activity of SNORA55-RST cells, demonstrating that global translation efficiency varies with SNORA55 expression.

**Fig. 3.**
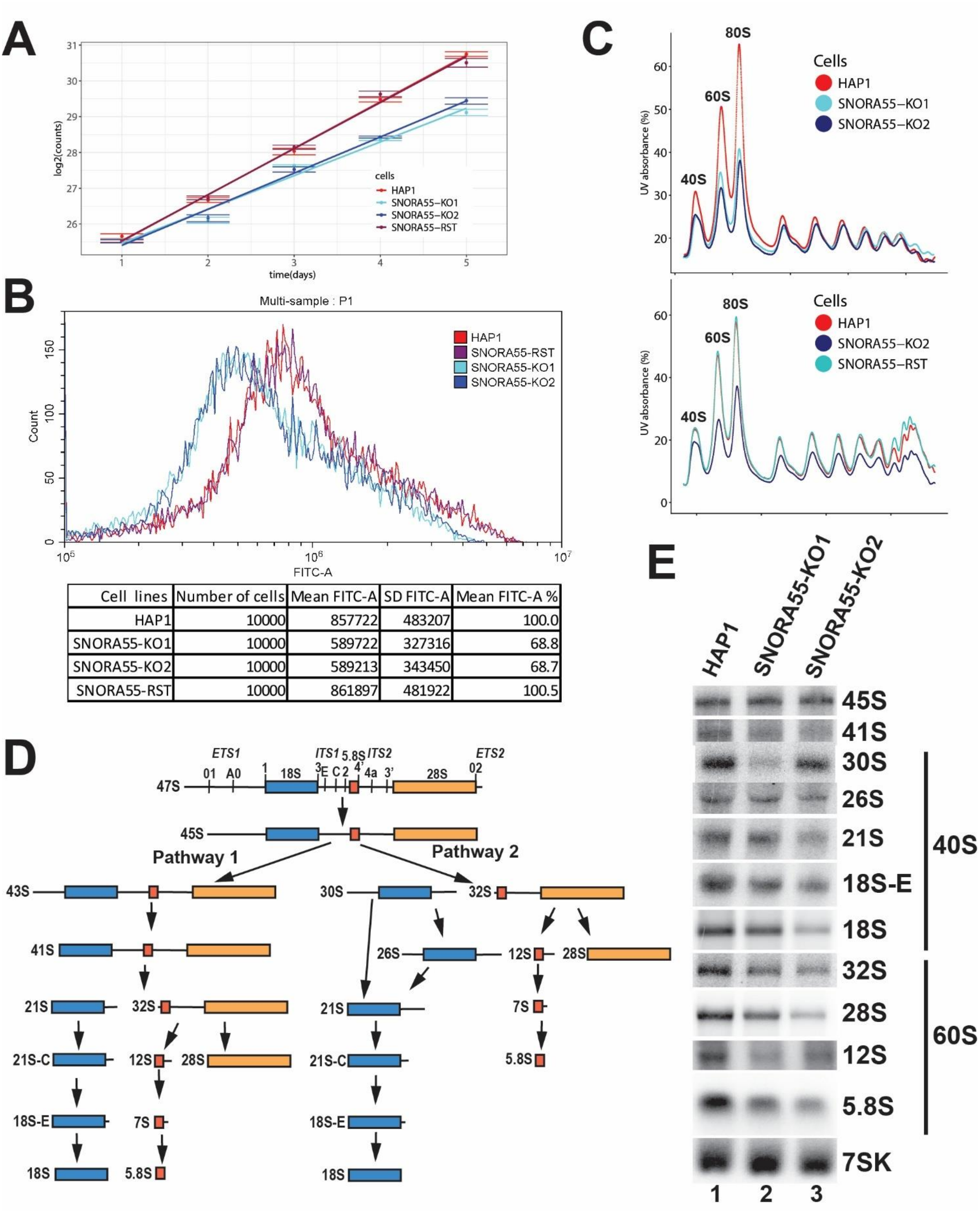
SNORA55 is required for efficient global translation and efficient ribosome biogenesis. **(A)** Comparison of the growth rates of human HAP1, SNORA55-KO1, SNORA55-KO2 and SNORA55-RST cells. Doubling times were determined by linear regression analysis of log2-transformed cell count data. ANOVA analysis revealed that differences between HAP1 and any of the SNORA55 knock-out cell lines were significant (p<0.0001) but the difference between HAP1 and SNORA55-RST cells (p=0.98) or between SNORA55-KO1 and SNORA55-KO2 cells (p=0.16) was not significant. **(B)** Monitoring of the nascent protein synthesis in wild-type and SNORA55-depleted HAP1 cells before and after restoration of SNORA55 accumulation. Total cellular fluorescence of individual intact cells (P1 population) reflecting the rate of global protein production was measured in a fluorescence-activated cell sorter. Distribution of the measured cellular fluorescence is represented as histograms. Upper panel, histograms of HAP1 (red), SNORA55-KO1 (cyan), SNORA55-KO2 (dark blue) and SNORA55-RST (violet) cells. Lower panel, table of sample size, mean and standard deviation values as well as relative mean values expressed as a percentage of the mean of HAP1 cells. Welch’s two-sample two-sided t-tests showed significant differences (p<0.0001) between HAP1 and either SNORA55-KO1 or SNORA55-KO2 cells but revealed no significant differences between SNORA55-KO1 and SNORA55-KO2 (p=0.91) or between HAP1 and SNORA55-RST cells (p=0.54). **(C)** Polysome profiling. Cellular extracts from control HAP1 as well as SNORA55-KO1, SNORA55-KO2 and SNORA55-RST cells were analyzed by velocity sedimentation on 10-50% sucrose gradients. Accumulation and distribution of ribosomal particles was monitored by UV absorbance. Quantification of peak heights obtained from 3 independent experiments is shown on Fig. 6F. **(D)** Human pre-rRNA processing with schematic representation of the human 47S primary rRNA transcript and the nucleolytic processing sites. Slightly simplified versions of the two alternative processing pathways leading to production of mature 18S, 5.8S and 28S rRNAs are indicated (4). **(E)** Pre-rRNA processing is compromised in the absence of SNORA55. Accumulation of pre-rRNA processing intermediates in control HAP1 and SNORA55-depleted SNORA55-KO1 and SNORA55-KO2 cells was monitored by northern blot analyses. Ribosomal precursors of the small (40S) and large (60S) subunits are indicated. The nonrelated 7SK snRNA was used as a loading control. Quantification of precursor and mature rRNA accumulation obtained from 6 independent experiments is shown on Fig. 7B.

To investigate the possible impacts of SNORA55 on ribosome function, we performed polysome profiling assays. From wild-type HAP1 and mutant SNORA55-KO cells, cytoplasmic cell lysates with equal protein contents were fractionated by centrifugation through 10-50% sucrose gradients (Fig. 3C, upper panel). Distribution of the free 40S and 60S subunits, the 80S monosomes and polysomes was followed by recording the ultraviolet (UV) absorbance profiles of the gradients. SNORA55-depleted cells displayed reduced quantities of 40S and 60S subunits and their 80S monosome and polysome fractions were also reduced. Importantly, expression of SNORA55 in SNORA55-RST cells restored the wild-type profile of separated ribosomes (Fig. 3C, lower panel). These observations raised the possibility that cellular ribosomal content might be reduced with SNORA55 depletion and could be the reason of the observed reduction of global cellular protein synthesis.

Efficient ribosome production might be perturbed by compromised rRNA processing. Mature-sized 18S, 5.8S and 28S rRNAs are excised from the 47S pre-rRNA through complex and ordered series of nucleolytic processing events which are accompanied with transient accumulation of various pre-rRNA processing intermediates (4) (Fig. 3D). To study the potential participation of SNORA55 in human pre-rRNA processing, we monitored the steady state accumulation levels of prominent pre-rRNA processing intermediates by northern blot analysis (Fig. 3E). Cellular RNAs obtained from equal number of HAP1, SNORA55-KO1 and SNORA55-KO2 cells were separated on a 1.2% agarose gel and tested with oligonucleotide probes specific for mature rRNAs and various pre-rRNA processing intermediates. For all cell lines, we observed equal quantities of the 45S pre-rRNA that is the longest detectable early precursor for mature rRNAs, indicating that neither synthesis nor conversion of the 47S nascent pre-rRNA into 45S pre-rRNA are compromised in the absence of SNORA55. On the contrary, accumulation of all subsequent pre-rRNA species, apart from the 30S pre-rRNA, in SNORA55-KO2 cells, showed statistically significant reduction in accumulation, suggesting that SNORA55 participates in ribosome production. In the two SNORA55-KO cell lines, we observed differences in the accumulation levels of the 30S and 18S-E precursors that may be due to cell line-specific equilibrium shift between the alternative pathways 1 and 2 or due to adaptation to the loss of SNORA55. Finally, in both cell lines lacking SNORA55, the mature 18S, 5.8S and 28S rRNA quantities were measured as about half of that of HAP1 cells. In summary, we observed a SNORA55 depletion-induced loss of early pre-ribosomal particles indicating a defect(s) in ribosome biogenesis leading to a reduced accumulation of both small and large ribosomal subunits.

### *In vivo* psoralen crosslinking of SNORA55 to pre-rRNA

The experiments presented thus far have demonstrated that human SNORA55 directs site-specific pseudouridylation of the 18S rRNA at U36, and promotes pre-rRNA processing and ribosome production. Since snoRNAs involved in ribosome biogenesis function through formation of transient base-pairing interactions with pre-rRNA sequences, we performed *in vivo* RNA-RNA psoralen crosslinking experiments to uncover potential SNORA55 and pre-rRNA interactions (Fig. 4A). The planar psoralen molecule can intercalate into the double helical regions of RNAs, and irradiation with long wave (365 nm) UV light can induce formation of psoralen-mediated photoreversible covalent bonds between pyrimidine bases in the opposite RNA strands. *In vivo* psoralen crosslinking had already been successfully used in our laboratory for identification of a pre-ribosomal target site of yeast snR30 (31).

**Fig. 4.**
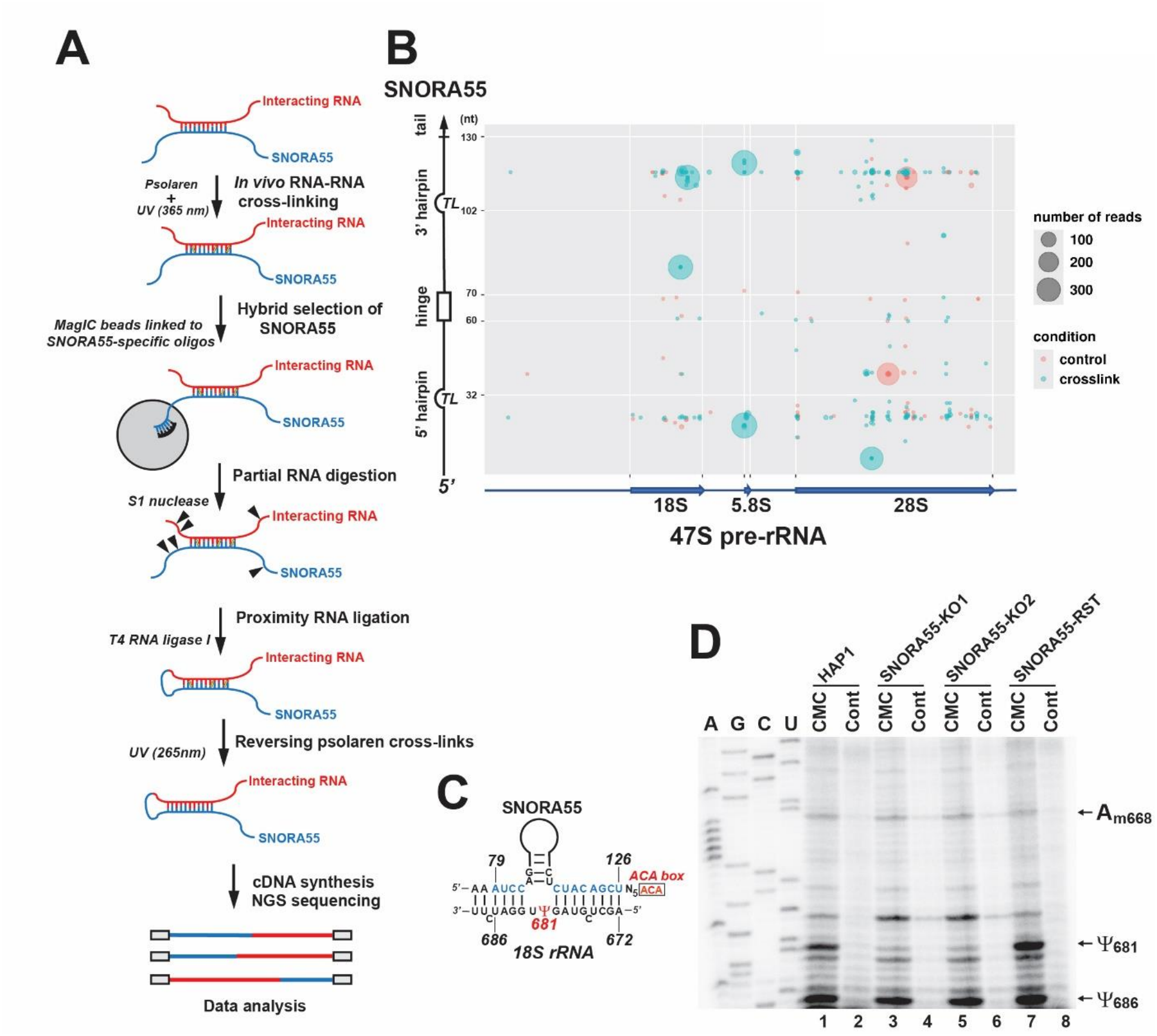
*In vivo* RNA crosslinking identifies SNORA55 as a guide RNA directing Ψ681 synthesis in the 18S rRNA. **(A)** A strategy for *in vivo* psoralen crosslinking and affinity purification of SNORA55. Schematic representation of the experimental method to capture *in vivo* RNA-RNA interactions of SNORA55 including crosslink with 4′-aminomethyltrioxsalen hydrochloride (AMT psoralen), specific purification of SNORA55 using MagIC beads, partial RNA fragmentation with S1 nuclease, proximity ligation with the single strand-specific T4 RNA Ligase I, reversing the crosslink and finally, small RNA cDNA preparation followed by NGS sequencing. **(B)** Positioning of the crosslinked sequences on the reference sequences of SNORA55 and 47S pre-rRNA. Each dot represents a deduplicated read and the size of the dots are proportional to the original read numbers before deduplication. Positions of the middle nucleotide of the ligated read fragments on the SNORA55 (y axis) and 47S pre-rRNA (x axis) sequences are used as coordinates for the dots. Schematic structures of the 47S pre-rRNA and SNORA55 are shown. Positions of mature 18S (3659-5527 nt), 5.8S (6605-6757 nt) and 28S rRNAs (7934-13007 nt) are indicated. The single-stranded hinge, tail and terminal loop (*TL*) regions of SNORA55 are shown. Control chimeric reads are represented by red dots while reads obtained after psoralen crosslinking are shown by cyan dots. **(C)** Proposed selection of U681 in the 18S rRNA for pseudouridylation by the internal loop of the 3’-terminal hairpin of SNORA55. Evolutionarily conserved nucleotides of the internal loop are in blue. **(D)** Depletion of SNORA55 abolishes Ψ681 formation in the 18S rRNA. Primer-extension mapping of U681 pseudouridylation in 18S rRNAs obtained from HAP1 and SNORA55-KO and SNORA55-RST cells after CMC treatment. RT stop signals provoked by the 2’-*O*-ribose-methylated Am668, the Ψ681 and Ψ686 residues are shown on the right.

Human HeLa cells were irradiated with long wave UV light in the presence or absence of a psoralen derivative (4′-aminomethyltrioxsalen hydrochloride) (Fig. 4A). After isolation of total cellular RNAs, SNORA55 was hybrid-selected with SNORA55-specific antisense oligonucleotides linked to magnetic nanoparticles, recovering about 20% of total SNORA55. The selected RNAs were partially fragmented with S1 nuclease, and after denaturation, the ends of crosslinked RNA fragments were proximity ligated with single strand-specific RNA ligase. The psoralen-mediated RNA crosslinks were reversed by short wave (256 nm) UV irradiation, cDNAs were prepared and subjected to NGS sequencing. The obtained sequence data sets were analyzed with the ChiRA workflow that had been developed for analysis of chimeric sequences (43). After selection of chimeric reads containing both SNORA55 and pre-rRNA sequences, we identified 1966 and 693 original chimeric SNORA55-pre-rRNA reads which corresponded to 0.006 % and 0.0009% of all SNORA55 sequence-containing reads for the crosslinked and control samples, respectively. The original chimeric reads could be converted into 227 (Crosslink) and 128 (Control) unique deduplicated sequences.

### The internal loop of the 3’-terminal hairpin of SNORA55 directs pseudouridylation of 18S rRNA at U681

Analysis of chimeric reads revealed potential interacting regions of SNORA55 and the 47S pre-rRNA. These putative interaction sites were projected on the SNORA55 and 47S pre-rRNA reference sequences through indication of the positions of the central nucleotides in the detected SNORA55 and 47S pre-rRNA fragments of the chimeric reads obtained for the crosslinked (cyan dots) and control samples (red dots) with dot sizes indicating the number of original chimeric reads (Fig. 4B).

Besides directing synthesis of Ψ36 in the 18S rRNA with its 5’-terminal pseudouridylation guide loop, the conserved internal loop in the 3’-terminal hairpin of SNORA55 could also function in pre-RNA pseudouridylation (Fig. 1B). To test this possibility, we selected the SNORA55-linked pre-rRNA sequences with known pseudouridylation sites. To our surprise, no SNORA55 crosslink was detected with the Ψ36-containing region of 18S rRNA. Nevertheless, two independent reads revealed a crosslink between the 3’-terminal hairpin of SNORA55 and the Ψ681-containing region of 18S rRNA. Thus far, no H/ACA snoRNA has been unambiguously assigned for pseudouridylation of 18S/U681. Several snoRNAs including SNORA14A, SNORA14B, SNORA50B and also SNORA55 have been suspected to direct synthesis of 18S/Ψ681 based on their potentials for forming interactions with 18S sequences surrounding U681 (44) (snoRNA Atlas). However, we noticed that the suspected 8 nt-long bipartite antisense sequence of SNORA55 implicated in Ψ681 synthesis can be extended by two upstream and four downstream antisense nucleotides, expanding the potential interaction to 6 bps upstream and 8 bps downstream helices both encompassing a bulged ribosomal cytidine (Fig. 4C).

In the two chimeric reads containing SNORA55 fragments and U681-containing 18S sequences, the SNORA55 sequences ranged from U96 to A134 or U137 corresponding to the descending strand of the 3’-terminal hairpin of SNORA55 and encompassing the C119 to U126 antisense nucleotides predicted to select U681 (Fig. 4C). The SNORA55-linked 18S sequences run from the C638 or G656 residues until the U681 substrate nucleotide. Primer extension mapping of the pseudouridylation state of 18S rRNA confirmed that synthesis of Ψ681 was fully abolished in SNORA55-depleted cells, while SNORA44-directed synthesis of Ψ686 remained unaffected (Fig. 4D, lanes 3 and 5). Restoration of SNORA55 expression in SNORA55-KO2 (SNORA55-RST) rescued synthesis of Ψ681 (Fig. 4D, lane 7). We concluded that both terminal hairpins of SNORA55 function in 18S rRNA pseudouridylation; while the 5’-terminal pseudouridylation guide loop of SNORA55 directs pseudouridylation of U36, its 3’-terminal guide loop directs synthesis of Ψ681.

### Both pseudouridylation guide loops of SNORA55 form additional pre-rRNA interactions not involved in pseudouridine synthesis

Amongst the 1966 original chimeric SNORA55-pre-rRNA reads obtained for the crosslinked sample, 256 reads contained more than two RNA fragments indicating that they are probably derived from illegitimate ligation of free RNA fragments. Likewise, out of the 639 original chimeric reads obtained for the non-crosslinked control sample, 360 sequences carried more than two SNORA55 and/or pre-rRNA fragments. Therefore, to reduce false discoveries, sequences composed of more than two RNA fragments were excluded from further analysis. The remaining 1710 chimeric reads pointed to a limited number of SNORA55 and pre-RNA interaction sites in the crosslinked sample (Fig. 5A). Out of 1710, 1676 reads represented six distinct abundant sequences while additional 24 reads were their close variants (Fig. 5B). These chimeric reads contained sequences corresponding to the raising or descending strands of the 5’- or 3’-terminal hairpin of SNORA55 and a pre-rRNA fragment with potential base-pairing capacities to the corresponding antisense regions of SNORA55, supporting the idea that they derived from ligation of *in vivo* crosslinked SNORA55 and 47S pre-rRNA sequences. Importantly, none of these chimeric reads were detected in the non-crosslinked sample.

**Fig. 5.**
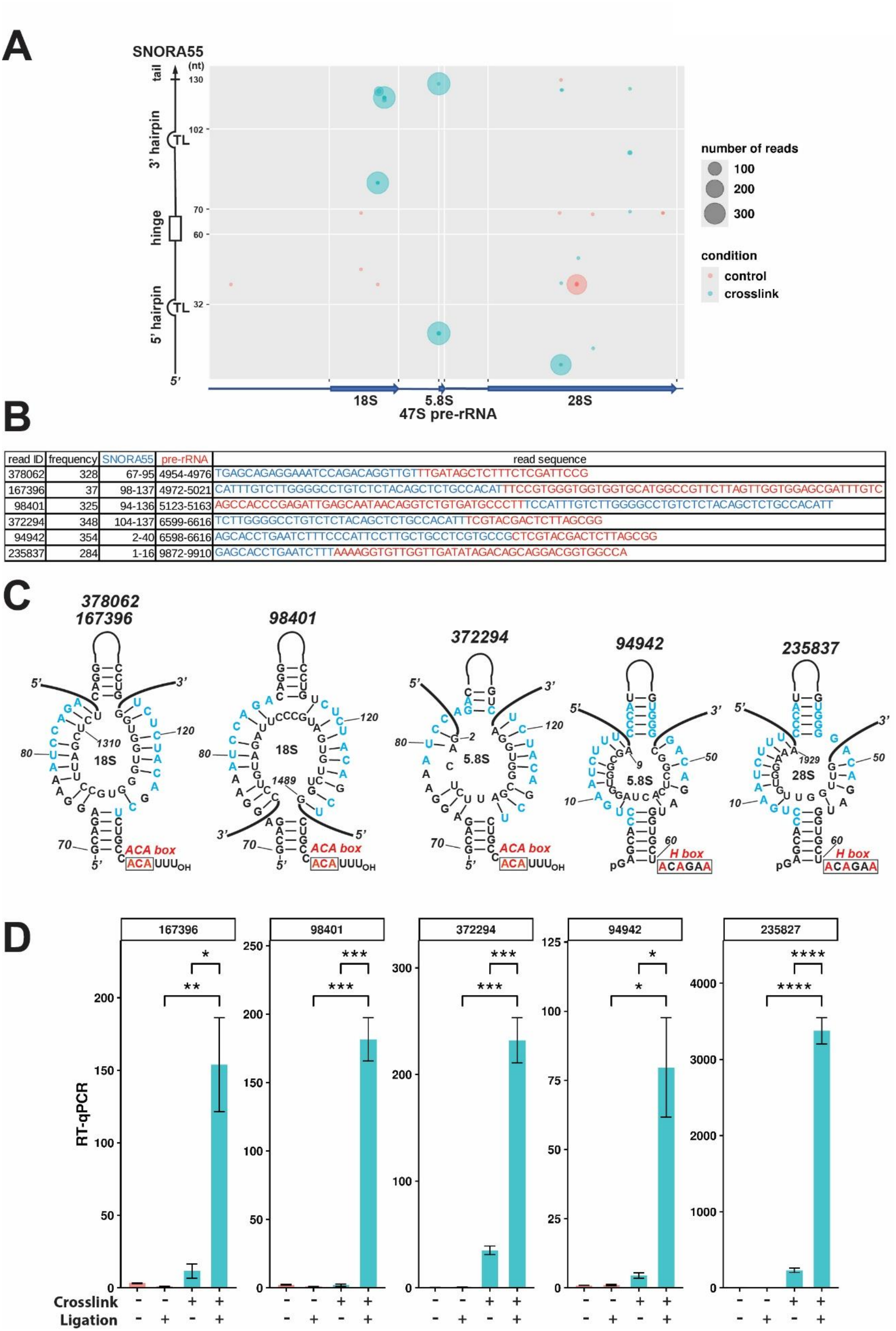
Identification of novel pre-rRNA and SNORA55 base-pairing interactions. **(A)** Positions of chimeric reads composed of one SNORA55 sequence fused to one pre-rRNA sequence. For other details, see legend for Fig. 4B. **(B)** Table of the six most frequent chimeric sequences. Read ID: identification number of the deduplicated read; frequency: the number of times the sequence was found among the original reads; SNORA55, the first and last nucleotides of the detected SNORA55 (URS000027BAE7_9606) fragments; pre-rRNA, the first and last nucleotides of pre-rRNA (URS0000ABD7E8_9606) fragments; read sequence: sequence of the read after adapter removal. SNORA55 sequences are in blue while pre-rRNA sequences are in red. **(C)** Proposed interactions formed by the 5’- and 3’-terminal pseudouridylation guide loops of SNORA55 with the crosslinked regions of human pre-rRNA. Based on the crosslink information derived from reads 378062, 167396, 98401, 94942, 372294 and 235837, the predicted base-pairing interactions formed between the two pseudouridylation guide loops of SNORA55 and the 18S, 5.8S and 28S sequences of human 47S pre-rRNA are shown. Numbering of the selected rRNA sequences correspond to the numbering of mature rRNAs. **(D)** Detection of SNORA55-preRNA chimeric RNAs in HAP1 cells after *in vivo* psoralen crosslinking and affinity purification. RT-qPCR quantification of chimeric RNAs performed with oligonucleotide primers specific for the 167396, 98401, 372294, 94942 and 235837 read sequences were achieved with (+) or without (-) psoralen crosslinking (Crosslink) and/or RNA ligation (Ligation). Quantities of PCR products were normalized to the co-purified SNORA55 quantities. Bars represent the mean ± SEM (n = 3). Results of Welch’s two-sample two-sided t-tests are indicated (*, p<0.05; **, p< 0.01, ***, p< 0.001, ***, p= 0.0001).

Closer inspection of the six chimeric sequences uncovered five potential base-pairing interactions formed by the 5’- or 3’-terminal pseudouridylation guide loops of SNORA55 with pre-rRNA sequences lacking potential pseudouridylation sites (Fig. 5C). The reads 378062 and 167396 revealed base-pairing interaction of the U1308-G1328 internal region of the 18S rRNA formed with the raising (upstream) and descending (downstream) antisense sequences of the 3’-terminal pseudouridylation guide loop of SNORA55, respectively. In contrast to canonical interactions of pseudouridylation guide loops which position the target sequence at the distal pocket of the loop (Fig. 1A), the bound 18S sequence is placed at the proximal pocket of the loop. This interaction is reminiscent of the previously described base-pairing architecture formed by the snR30 H/ACA snoRNA with 18S sequences supporting the pre-rRNA processing (31).

The pseudouridylation guide loop of the 3’-terminal hairpin of SNORA55 was also implicated in formation of an interaction with the G1489-C1512 internal sequences of the 18S rRNA (read 98401). Although, this interaction formally conforms to a canonical pseudouridylation guide RNA and target RNA interaction, it lacks a potential substrate uridine for pseudouridylation.

Remarkably, overlapping sequences in the 5’ end region of 5.8S rRNA (G2-A17 and A9-C26) were proposed to interact both with the 3’- and 5’-terminal pseudouridylation guide loops of SNORA55 as witnessed by reads 372294 and 94942, respectively. Importantly, both 5.8S rRNA sequences crosslinked to SNORA55 were 5’-terminally extended by natural ITS1 flanking sequences, demonstrating that SNORA55 interacts with pre-rRNAs rather than mature rRNAs. Finally, the 5’-terminal pseudouridylation guide loop of SNORA55 was found to be associated with the A1929-G1942 internal region of the 28S rRNA (read 235837). In summary, our *in vivo* crosslinking experiment supported the intriguing idea that both pseudouridylation guide loops of SNORA55, besides directing pseudouridylation of the 18S rRNA, form additional pseudouridylation-independent non-cognate base-pairing interactions with 18S, 5.8S and 28S sequences in the nascent pre-rRNA.

To validate the detected pseudouridylation-independent pre-rRNA interactions of SNORA55, we repeated the crosslink experiments in HAP1 cells with or without the proximity RNA ligation step. Presence of the expected chimeric RNAs was confirmed by RT-qPCR using specific oligonucleotide primers (Fig. 5D). We readily detected the crosslink- and ligation-dependent formation of chimeric RNAs for the 167396, 98401, 372294, 94942 and 235837 read sequences. We failed to detect chimeric RNAs with the 378062 read sequence, although the corresponding SNORA55 and 18S rRNA interaction was unambiguously corroborated by detection of a chimeric RNA representing the 167396 read sequence. Likewise, our RT-qPCR analyses failed to detect chimeric RNAs formed between SNORA55 and 18S rRNA sequences around Ψ681, further confirming the observation that pseudouridylation-related interactions are challenging to capture by psoralen crosslinking.

### The guide loops of SNORA55 function both in 18S rRNA pseudouridylation and pre-rRNA maturation

Besides directing pseudouridylation of the 18S rRNA (Fig. 2E and 4D), SNORA55 is required for efficient ribosome production, protein synthesis and cell growth (Fig. 3). Therefore, we hypothesized that the newly identified base-pairing interactions between SNORA55 and the pre-rRNA might support efficient ribosome biogenesis. To validate this assumption, we analyzed the function of mutant SNORA55 RNAs carrying altered 5’- and 3’-terminal pseudouridylation guide loop sequences (Fig. 6A). Replacement of the raising 76-GAA-78 and descending 124-AG-125 nucleotides for 76-AUC-78 and 124-CA-125 was predicted to prevent formation of the newly identified pre-rRNA interactions with the 3’-terminal pseudouridylation guide loop of SNORA55-M1 (Fig. 5C) but was not expected to fully abolish synthesis of 18S/Ψ681 as the minimal number of base-pairing nucleotides (4+4 nt) naturally found in some snoRNAs was kept. In the 5’-terminal guide loop of SNORA55-M2, replacement of the 11-AUCUUU-16 nucleotides with the complementary 11-UAGAAA-16 sequences, besides disrupting 18S/U36 pseudouridylation, abolished the ability of SNORA55-M2 to form the newly identified base-pairing interactions with nascent 5.8S and 28S rRNAs (Fig. 5C). The mutant SNORA55-M1, SNORA55-M2 and SNORA55-M1&2 (carrying both M1 and M2 mutations) RNAs, together with wild-type SNORA55 (SNORA55-RST), were expressed in SNORA55-KO2 cells by using the pIRESpuro/GL expression system (Fig. 2A). RNase A/T1 protection demonstrated that all ectopically expressed SNORA55 accumulated even more efficiently in the transformed SNORA55-KO2 cells than the endogenous SNORA55 did in wild-type HAP1 cells (Fig. 6B).

**Fig. 6.**
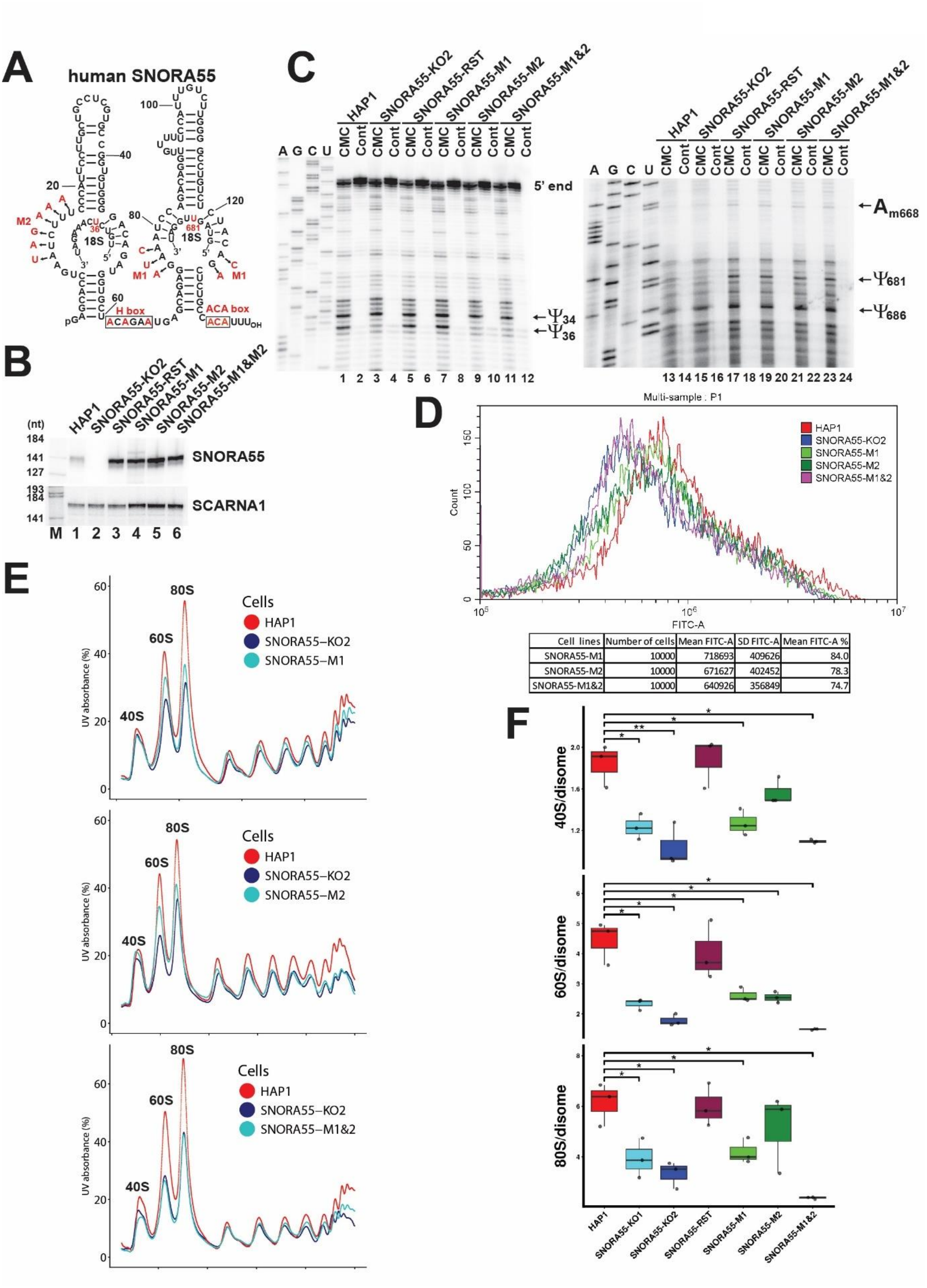
Both pseudouridylation guide loops of SNORA55 are essential for efficient ribosome accumulation and protein synthesis. **(A)** Alteration of the 5’- and 3’-terminal guide loop sequences of human SNORA55. Predicted two-dimensional structure of SNORA55 is shown. Arrows indicate nucleotide alterations (in red) in the SNORA55-M1 and SNORA55-M2 mutant RNAs. Residual base-pairing capacities of SNORA55-M1 and M2 RNAs with pre-rRNA sequences encompassing the U36 and U681 pseudouridylation sites of 18S rRNA are shown. **(B)** Accumulation of human SNORA55 RNAs. Cellular RNAs extracted from control and SNORA55-depleted HAP1 (SNORA55-KO2) cells or from SNORA55-depleted cells expressing wild-type (SNORA55-RST) or mutant SNORA55 RNAs (as indicated above the lanes) were hybridized with corresponding sequence-specific antisense RNA probes and digested with a mixture of RNase A and T1. The protected probe RNAs were analyzed on a 6% sequencing gel and visualized by autoradiography. **(C)** Primer extension mapping of 18S rRNA pseudouridylation in human HAP1 cells lacking (SNORA55-KO2) or expressing wild-type (SNORA55-RST) and mutant SNORA55-M1, -M2 or -M1&2 RNAs. Lanes CMC and Cont, indicate CMC-treated and non-treated test RNAs, respectively. The positions of known pseudouridylation and 2’-*O*-ribose methylation sites are indicated. Lanes C, U, A and G, represent dideoxy sequencing reactions performed on a recombinant plasmid carrying a human 18S rRNA gene. **(D)** Measuring nascent protein synthesis in the indicated HAP1 cell lines. Upper panel, histograms of HAP1 (red), SNORA55-KO2 (dark blue), SNORA55-M1 (light green), SNORA55-M2 (dark green) and SNORA55-M1&2 (pink) cells. Lower panel, table completing table of Fig. 3B. Welch’s two-sample two-sided t-tests showed significant differences (p<0.0001) between HAP1 and either SNORA55-M1, -M2 or -M1&2 expressing cells. **(E)** Polysome profiling. Cellular extracts prepared from the indicated cell lines were analyzed by sucrose gradient sedimentation. For details, see the legend to Fig. 3C. **(F)** Quantification of peak heights after polysome profiling. Peak heights from three polysome profiling experiments for each cell line were measured and normalized to the heights of disomes as internal controls. The obtained relative height values were compared in Welch’s two-sample two-sided t-tests and significant differences are indicated (*, p<0.05; **, p< 0.01).

Primer extension mapping showed that neither SNORA55-M2 nor SNORA55-M1&2 supported 18S/U36 pseudouridylation (Fig. 6C, lanes 9 and 11), while wild-type SNORA55 and SNORA55-M1 reestablished Ψ36 formation upon expression in SNORA55-depleted cells (lanes 5 and 7). Mapping of 18S/U681 pseudouridylation revealed that all ectopically expressed mutant SNORA55 RNAs even those carrying the M1 mutation supported U681 pseudouridylation (lanes 17, 19, 21 and 23). In wild-type HAP1 cells, Ψ681 synthesis is expected to be about 65-70% efficient (2), the even higher U681 pseudouridylation efficiency observed in pIRESpuro/GL-transformed SNORA55-KO2 cells might be explained by the elevated accumulation of the ectopically expressed SNORA55 RNAs. Since SNORA55 is required for efficient cellular protein synthesis (Fig. 3B), we investigated whether the M1 and M2 mutations interfere with ribosome function. We compared the nascent protein synthesis activities of wild type HAP1 cells to that of SNORA55-KO2, SNORA55-M1, SNORA55-M2 and SNORA55-M1&2 cells by using the HPG incorporation and fluorescence detection approach (Fig. 6D). As expected, the obtained histograms revealed the highest translational activities for wild-type control HAP1 cells. Compared to the translational activity of HAP1, the native protein synthesis rates were reduced by about 15 and 20%, respectively, in cells accumulating SNORA55-M2 or SNORA55-M1 RNAs. Cells accumulating SNORA55-M1&2 showed an even more important decrease of 26% in global protein synthesis, indicating that both pseudouridylation guide loops of SNORA55 are crucial for efficient protein synthesis in an additive manner.

Polysome profiling experiment showed that the quantities and distribution of ribosomes and ribosomal subunits were similar in SNORA55-M1&2 and SNORA55-KO2 cells (Fig. 6E, lower panel). In SNORA55-M1 cells, where both SNORA55-guided pseudouridines are efficiently synthesized, quantities of both ribosomal subunits as well as of 80S monosomes and polysomes were reduced albeit to a lesser extent than in SNORA55-KO2 cells (Fig. 6E, upper panel). This confirmed the idea that nucleotide modification function of SNORA55 can be uncoupled from its role played in efficient ribosome production. Finally, for SNORA55-M2 cells, while the peak of 40S ribosomal subunits was comparable to that of HAP1 cells, accumulation of the 60S subunit, the 80S monosome and the larger polysomes was moderately reduced (Fig. 6E, middle panel).

Comparison of relative peak heights of polysome profiles of HAP1, SNORA55-KO1, SNORA55-KO2, SNORA55-RST, SNORA55-M1, SNORA55-M2 and SNORA55-M1&2 cells showed that the 40S, 60S and 80S peaks were significantly reduced in the absence or after mutation of the 3’-terminal guide loop of SNORA55 (Fig. 6F). An alteration or lack of the SNORA55 5’-terminal guide loop sequences resulted in a significant decrease of the 60S peak or both the 60S and 80S peaks, respectively, most probably through a primary negative impact on 60S subunit production. Taken together, these observations strongly support the hypothesis that the newly discovered pseudouridylation-independent pre-rRNA base-pairing interactions of SNORA55 formed with its 3’-terminal guide loop and the nascent 18S and 5.8S sequences or with its 5’-terminal guide loop and the future 28S and 5.8S sequences are essential for efficient production of the corresponding ribosomal subunits.

To investigate the possible impacts of SNORA55 mutations on pre-rRNA maturation, we monitored the accumulation levels of pre-rRNAs by northern blot analysis of cellular RNAs obtained from HAP1 cells lacking or expressing wild-type and mutant SNORA55 RNAs (Fig. 7A and B). As expected, the steady-state accumulation levels of mature 18S, 28S and 5.8S rRNAs and the pre-rRNAs processing intermediates showed no significant differences in control HAP1 and SNORA55-RST cells (Fig. 7A, lanes 1 and 3, and 7B). In SNORA55-KO1, SNORA55-KO2 and SNORA55-M1&2 cells, the mature 18S, 28S and 5.8S rRNAs and the 41S, 26S, 21S, 18S-E, 32S and 12S pre-rRNAs exhibited similarly reduced accumulation levels (Fig. 7A, lanes 2 and 6 and Fig. 7B), indicating that the presence of the intact pseudouridylation guide loops of SNORA55 are important for efficient ribosome biogenesis.

**Fig. 7.**
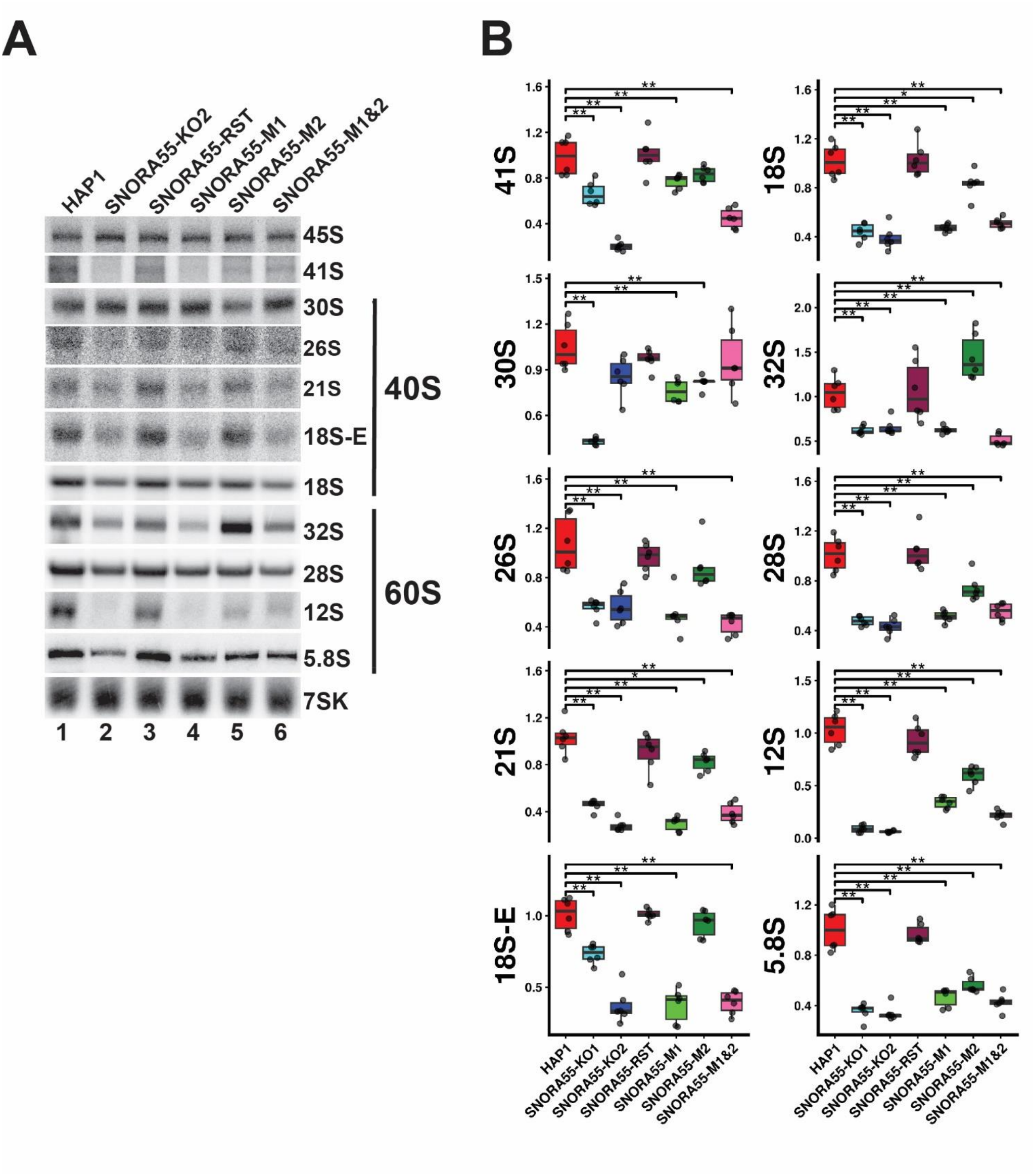
Both pseudouridylation guide loops of SNORA55 are essential for efficient ribosome biogenesis. **(A)** Northern blot analyses of the steady-state accumulation of mature rRNAs and the major pre-rRNA processing intermediates in human HAP1 cells lines lacking or expressing with-type or mutant SNORA55 RNAs as indicated. For further information, see the legends to Fig. 3D and E. **(B)** Quantification of precursor and mature rRNA accumulation after northern blot detection. Band intensities from six independent northern blot experiments for each cell line were measured and normalized to the band intensities of the 45S pre-rRNA as internal controls. The obtained relative intensity values were compared in Welch’s two-sample two-sided t-tests and significant differences are indicated (*, p<0.05; **, p< 0.01).

In SNORA55-M1 cells, the mature 18S rRNA as well as its 26S, 21S and 18S-E precursors showed compromised accumulations similar to those observed in SNORA55-KO cells (Fig. 7A, lanes 4 and 2, and 7B). Compared to the control HAP1 cells, the accumulation levels of mature 5.8S and 28S rRNAs and also their 41S, 31S and 12S precursors were reduced in SNORA55-M1 cells, although the 5.8S and 28S levels were higher than those measured in SNORA55-KO2 cells (lanes 4 and 2).

Finally, in SNORA55-M2 cells, the accumulation levels of mature 5.8S and 28S rRNAs were reduced as compared to HAP1 cells, but they remained above the levels of 5.8S and 28S rRNAs measured in SNORA55-KO2 cells (Fig. 7A, lanes 5, 1 and 2, and Fig. 7B). While the 12S pre-rRNA accumulated less efficiently in SNORA55-M2 cells, we noticed a specific increase in the steady-state level of the 32S pre-rRNA that serves as a common precursor for 5.8S and 28S rRNAs, arguing for a delay in its nucleolytic processing (Fig. 3D). Levels of the 18S rRNA and its 30S and 21S precursors were slightly reduced in SNORA55-M2 cells as compared to HAP1 cells, and no perturbation was observed in the accumulation levels of the 26S and 18S-E pre-rRNAs. We concluded that the M2 mutation specifically affects the biogenesis of the large ribosomal subunit and probably indirectly that of the small ribosomal subunit via shared early precursors.

In summary, we observed inefficient large ribosomal subunit synthesis in absence or mutation of either of the SNORA55 internal loops and an additional decrease in the production of the small ribosomal subunit in the absence or mutation of the 3’-terminal internal loop. This decrease in the production of ribosomes is reflected in the altered accumulation levels of ribosomal fractions observed by polysome profiling. The observed biological impacts on ribosome production are in accord with the prediction that the pseudouridylation-independent base-pairing of SNORA55 with the early ribosomal precursor RNAs are biologically functional.

### The 3’- and 5’-terminal SNORA55 guide loops cannot fully support large ribosomal subunit biogenesis when provided as separate molecules

Large ribosomal subunit production was compromised in cells expressing SNORA55 RNAs carrying an altered 5’- or 3’-terminal pseudouridylation guide loop. However, ribosome production was inhibited to a lesser extent than in cells lacking SNORA55, suggesting that the two guide loops function in a cooperative (additive) manner. On the other hand, the base-pairing interactions of the 5’ end region of the 5.8S rRNA formed with the 5’- and 3’-terminal guide loops of SNORA55 overlap with each other, excluding their simultaneous existence. To better understand the biological function of SNORA55 played in the large ribosomal subunit production, we tested the consequences of co-expression of the SNORA55M1 and SNORA55M2 RNAs in SNORA55-KO2 cells using the pIRESpuro2/GL/SNORA55M1_M2 expression construct which allowed efficient expression of both RNAs from two neighboring intronic regions (Figs 8A and 8B).

**Fig. 8.**
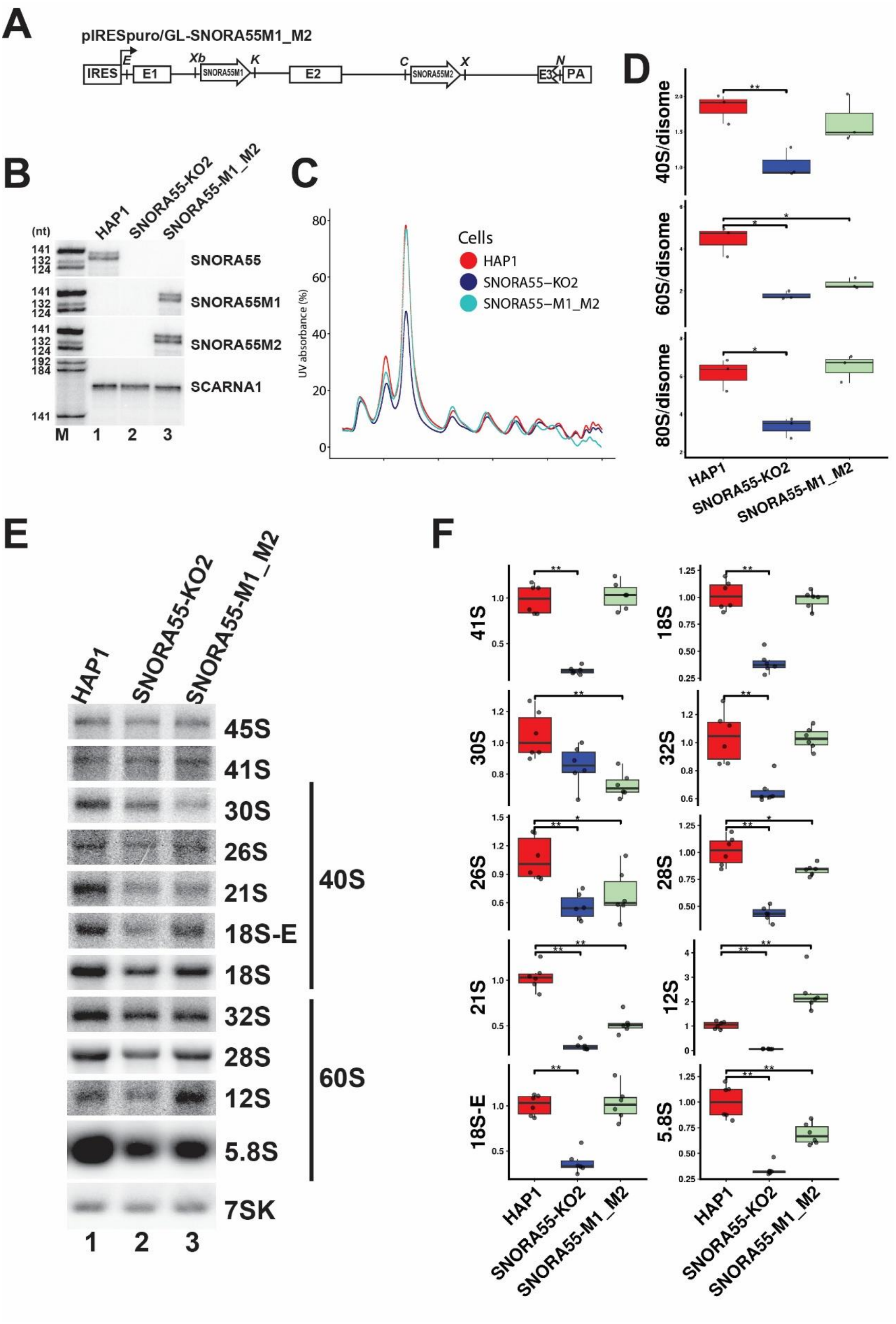
Pseudouridylation guide loops of SNORA55 in trans cannot completely rescue efficient large ribosomal subunit biogenesis. **(A)** Schematic structure of the pIRESpuro2/GL/SNORA55M1_M2 expression construct used for co-expression of SNORA55-M1 and -M2. The coding regions of the human *SNORA55M1* and *M2* genes were inserted into the first and second introns of a truncated β-globin gene (E1–E3) placed under the control of an internal ribosomal entry site (IRES) of the pIRESpuro2 expression plasmid. The polyadenylation signal (PA) and the relevant restriction sites are indicated (*E*, EcoRI; *Xb*, XbaI; *K*, KpnI; *C*, ClaI; *X*, XhoI; *N*, NotI). The resulting pIRESpuro/GL-SNORA55M1_M2 plasmid was stably transfected into SNORA55-KO2 cells. **(B)** SNORA55-M1 and -M2 accumulation. RNAs isolated from HAP1, SNORA55-KO2 and SNORA55-M1_M2 cells were measured by RNase A/T1 protection analyses using sequence-specific antisense probe RNAs. The protected RNA fragments were analyzed on a 6% sequencing gel. RNA quality was verified by mapping of SCARNA1. Lane M, single-stranded DNA size markers in nucleotides. **(C)** Polysome profiling. Cellular extracts from HAP1, SNORA55-KO2 and SNORA55-M1_M2 cells were analyzed by velocity sedimentation on 10-50% sucrose gradients. For other details, see the legend to Fig. 3C. **(D)** Quantification of peak heights after polysome profiling. For details, see the legend to Fig. 6F. **(E)** Northern blot detection of the mature rRNAs and the major pre-rRNA processing intermediates in human HAP1, SNORA55-KO2 and SNORA55-M1_M2 cells lines. For further information, see the legends to Fig. 3D and E. **(F)** Quantification of precursor and mature rRNA accumulation after northern blot detection. For further information, see the legend to Fig. 7B.

Polysome profiling of SNORA55M1_M2 cells revealed a reduced accumulation of the large ribosomal subunit compared to control HAP1 cells, while no significant decrease was detected for the other ribosomal peaks (Fig. 8C and D).

Northern blot analysis of ribosome biogenesis confirmed perturbed synthesis of the large ribosomal subunit with 28S and 5.8S rRNA levels similar to that observed in SNORA55-M2 cells (Fig. 8E and F). Contrary to SNORA55-M2 cells, we observed no increased accumulation of the 32S precursor but an elevated accumulation of the 12S pre-rRNA was apparent, suggesting a delay of its maturation. Production of the small ribosomal subunit showed no significant deficiency, although we detected decreased accumulation of its early (30S, 26S and 21S) but not of its late (18S-E) precursors.

We concluded that cellular presence of wild-type 3’- and 5’-terminal guide loops when located on distinct SNORA55 molecules cannot rescue production of the large subunit, suggesting a functional interplay between the two guide loops important for efficient ribosome production.

## DISCUSSION

Implication of the human SNORA55 box H/ACA snoRNA in prostate cancer progression prompted us to reinvestigate the molecular function of SNORA55 in cultured human cells (37). Our study revealed that the 5’- and 3’-terminal pseudouridylation guide loops of SNORA55 form seven independent pre-rRNA base-pairing interactions, two of these interactions direct 18S rRNA pseudouridylation at U36 and U681 following the canonical target selection strategy of pseudouridylation guide snoRNAs. However, the remaining five non-cognate pre-rRNA interactions formed by the 5’-(2 interactions) and 3’-terminal (3 interactions) guide loops, instead of directing rRNA pseudouridylation, are required for efficient ribosome production. A mutation (M1) of the 3’-terminal pseudouridylation guide loop interfered with efficient accumulation of both ribosomal subunits, but did not lead to a loss in rRNA pseudouridylation providing evidence that the two functions of SNORA55 in nucleotide modification and in pre-rRNA processing are independent from one another. The notion that snoRNPs with canonical H/ACA pseudouridylation guide loops can have additional functions in processing of the pre-rRNAs is an unexpected discovery, opening a conceptually new aspect of snoRNP-promoted ribosome biogenesis.

It is widely believed that snoRNPs interact with the nascent pre-rRNA co-transcriptionally or concomitantly with ribosome assembly (45–47). During ribosome assembly, the pre-rRNA needs to be folded by a dynamic and error-prone process assisted by binding of various assembly factors, specialized snoRNPs and ribosomal core proteins. Binding of canonical snoRNPs through RNA-RNA base-pairing interactions unavoidably influences the folding of the pre-rRNA and although the impact of individual nucleotide modification-related interactions on ribosome production is too subtle to be detected, it was speculated that binding of modification guide H/ACA snoRNPs altogether contribute to proper folding of the pre-rRNA (48). When regions of the pre-rRNA are misfolded, the pre-rRNA might be trapped in a non-native conformation leading to an assembly-incompetent RNP formation and subsequent degradation. Accordingly, biologically important chaperoning interactions of specialized snoRNPs were revealed by inefficient ribosome production in absence of the snoRNP.

Ever since the importance of base-pairing of snoRNAs to pre-rRNA sequences was recognized for rRNA processing, special attention has been payed to experimental detection of transient snoRNA-pre-rRNA helices in living cells. The first interactomes were obtained through protein-dependent crosslinking of snoRNAs to pre-rRNA sequences (49–52). Concurrently, several psoralen-mediated crosslinking approaches have been reported for global mapping of RNA-RNA interactions in living cells, including PARIS (53), LIGR-Seq (54), SPLASH (55), COMRADES (56). Inspired by these studies, we applied a new strategy for mapping of the pre-rRNA binding sites of SNORA55. Our approach included psoralen-mediated *in vivo* crosslinking followed by specific snoRNA selection, RNA proximity ligation, cDNA synthesis and NGS sequencing. During this procedure, the covalently crosslinked SNORA55 and its putative target RNAs were co-purified by hybrid-selection with SNORA55-specific oligonucleotides immobilized on magnetic beads in order to increase detection efficiency and to improve stringency.

Efforts for C/D snoRNP-pre-rRNA interactomes provided satisfactory results, but under identical conditions, H/ACA snoRNP interactions were poorly captured. Our SNORA55 crosslinking experiment further confirmed the conclusion that mapping of H/ACA snoRNA-pre-rRNA interactions supporting site-specific rRNA pseudouridylation is technically challenging. Although SNORA55 was unambiguously demonstrated to participate in 18S/Ψ36 and 18S/Ψ681 synthesis (Fig. 2E and 4D), our crosslinking experiment failed to detect any SNORA55 contacting 18S rRNA sequences around Ψ36, and only two independent reads revealed a crosslink between SNORA55 and the 18S rRNA region containing Ψ681. This might indicate that transient base-pairing of antisense elements directing rRNA pseudouridylation is of short duration; after isomerization of the target uridine, the nascent pseudouridine itself triggers H/ACA snoRNP release via Gar1-accelerated conformational change of dyskerin (57). In contrast, snoRNP interactions supporting pre-rRNA maturation, most likely through influencing local rRNA folding, might last longer and might even be unfolded belatedly by trans-acting helicase activities (49,58), leaving sufficient time for psoralen intercalation. It is noteworthy that kethoxal-mediated *in vivo* RNA crosslinking has recently captured 12 H/ACA snoRNA interactions successfully with their predicted pre-rRNA target regions (59), suggesting a possible improvement of *in vivo* H/ACA snoRNA crosslinking in future experiments.

Besides bona fide 2’-*O*-methylation guide interactions, numerous non-cognate snoRNA interactions were documented during identification of box C/D snoRNA binding sites on pre-rRNAs (49,51). Instead of directing methylation, the non-cognate box C/D snoRNA interactions are believed to support pre-rRNA conformational changes during pre-rRNA folding and ribosome assembly. Less is known about the non-cognate pre-rRNA interactions of H/ACA snoRNAs, since thus far, only two H/ACA snoRNAs, snR30 and snR10 have been shown to participate in rRNA processing and ribosome assembly, both supporting production of the small ribosomal subunit. With our current work, we provide evidence that depletion of SNORA55 interferes with efficient pre-rRNA processing, production of both ribosomal subunits, global protein synthesis and cell growth. Support of efficient pre-rRNA processing, ribosome assembly and protein synthesis is achieved via non-cognate interactions between the pre-rRNA and the bi-functional 5’- and 3’-terminal pseudouridylation guide loops that show dynamic structural flexibility already demonstrated for H/ACA snoRNAs with dual guide capacity (38). The non-cognate SNORA55-pre-rRNA interactions involve the entire internal guide loop regions and they frequently encompass nucleotide mismatches. In a previous *in vitro* study, it was shown that target RNA base-pairing with H/ACA snoRNPs can be uncoupled from pseudouridine formation and near-cognate target RNAs, even with mismatches, can bind with high affinity (60). In contrast to the pseudouridylation target sequences occupying the distal part of the internal loop, the pre-rRNA sequences implicated in non-cognate interactions form helical three-way junctions either with the proximal or the distal part of the internal loop and fail to position a target uridine at the catalytic center of dyskerin.

The 3’-terminal guide loop of SNORA55, that is needed for efficient small ribosomal subunit production, forms two contacts with the nascent 18S rRNA: it interacts with the descending strand of the future helix 33 (H33) continued as the raising strand of H34 as well as with the descending strand of H34 and H32 (Fig. 9A). The pre-rRNA three-way helical junctions are prone to misfolding and their correct folding necessitates preventive actions of chaperones such as ribosome assembly factors and snoRNAs (61). Thus, base-pairing of SNORA55 with the pre-rRNA inevitably has a direct impact on pre-rRNA folding and could prevent premature folding or misfolding of the three-helix junction of H32, H33 and H34 in the head domain. Interestingly, the detected pre-rRNA interaction sites of SNORA55 overlap with the documented binding site of the yeast nucleolar RNA-binding protein Cms1 that coordinates 90S pre-ribosome assembly (62). Elevated accumulation of CMSS1, the human homolog of Cms1, correlates with poor prognosis of non-small-cell lung cancer, diffuse large B-cell lymphoma and hepatocellular carcinoma (63–65), pointing to a possible shared functional role of SNORA55 and Cms1/CMSS1 in preventing misfolding of the H32-H33-H34 three-way helical junction in the early 90S pre-ribosome and enhancing tumorigenesis via increased ribosome production (66).

**Fig. 9.**
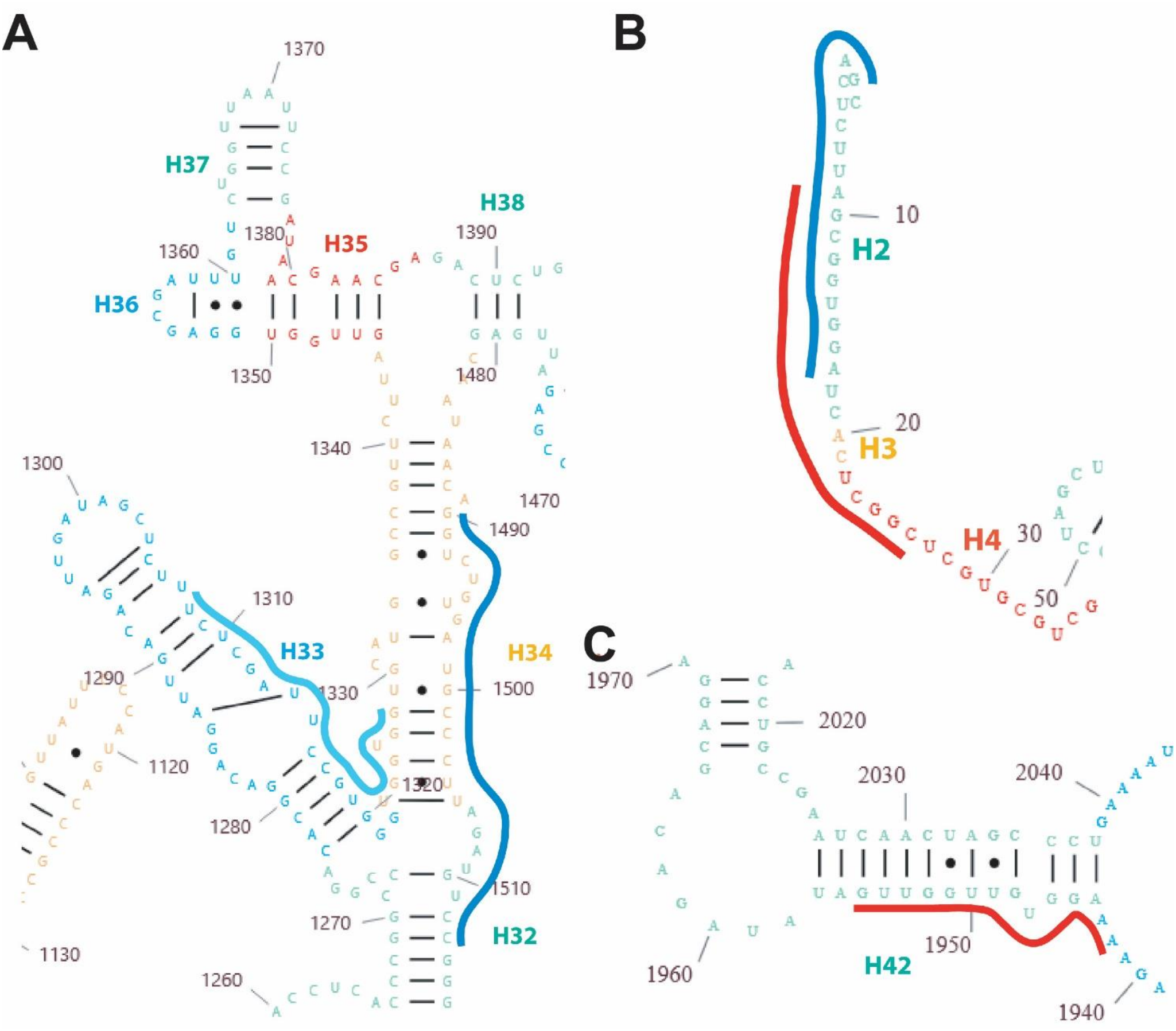
The 5’- and 3’-terminal guide loops of SNORA55 interact with pre-rRNA sequences located in well-structured regions in mature 18S, 5.8S and 28S rRNAs. **(A)** Nascent 18S rRNA sequences (from G1308 to G1324 and from G1490 to C1513) associated with the 3’-terminal pseudouridylation guide loop of SNORA55 are indicated by light and dark blue lines on the structure of the mature 18S rRNA adopted from RiboVision2 (69). H, helices of the mature ribosome are indicated. **(B)** Overlapping sequences in the 5’-end region of nascent 5.8S rRNA that interact with the 5’- and 3’-terminal guide loops of SNORA55 are highlighted by red and blue lines, respectively. 5.8S regions involved in formation of helices H2, H3 and H4 with the A411-G421, G370-U371 and C331-C342 28S rRNA sequences in the large ribosomal subunit are indicated. **(C)** 28S rRNA sequences interacting with the 5’-terminal guide loop of SNORA55 are highlighted by a red line on the secondary structure of the mature 28S rRNA.

Alterations of the 5’- and the 3’-terminal pseudouridylation guide loops have a cumulative negative impact on accumulation of the large ribosomal subunit. *In vivo* crosslinking revealed non-cognate interactions of both pseudouridylation guide loops of SNORA55 with an overlapping 5’-terminal region of nascent 5.8S rRNA (Fig. 9B). Co-transcriptional binding of SNORA55 to the future 5.8S rRNA 5’-terminal sequences in the nascent pre-rRNA would prevent its base-pairing or its misfolding before its helices could be formed with the subsequently synthesized internal 28S rRNA sequences. Although binding of one SNORA55 guide loop to this region would interfere with binding of the other, mutation in any of the guide loops of SNORA55 compromises efficient large subunit synthesis the same way as separation of the two guide loops into two RNA molecules does. We propose a synergistic action for the two guide loops in ribosome production: it is very likely that the residence time of SNORA55 on the pre-rRNA is too short to safeguard the transient single-stranded nature of the future 5’ terminus of 5.8S rRNA. However, the dissociating SNORA55 guide loop immediately positions another potent guide loop in the vicinity of the targeted sequence and further reduces the probability of its misfolding. This synergistic action may also be proposed for the action of the 3’-terminal guide loop in chaperoning the future three-helix junction of H32, H33 and H34: dissociation of SNORA55 from one interaction site places the very same guide loop in the vicinity of the second interaction site and increases the probability of a base-pairing interaction due to increased local concentration of available SNORA55.

The 5’-terminal pseudouridylation loop of SNORA55 also interacts with helix 42 sequences of the nascent 28S rRNA (Fig. 9C). This interaction might control timely formation of H42 that is a structural pivot for H43-H44 known as the GTPase associated center. Interestingly, mutation of the 5’-terminal loop leads to an increased accumulation of the 32S pre-rRNA suggesting a delay of the nucleolytic cleavage of ITS2 at site 3’. It remains to be explored if misfolding of H42 could have an impact on ITS2 processing.

During the past decades, hundreds of H/ACA RNAs have been identified and classified as pseudouridylation guide snoRNAs based on their predicted ribosomal target uridine selection capacities. Since SNORA55 having both a guiding and structural role in ribosome biogenesis is structurally undistinguishable from canonical pseudouridylation guide snoRNAs, we assume that additional bifunctional H/ACA snoRNPs exist in the inventory of pseudouridylation guide snoRNAs. It is very likely that H/ACA snoRNPs establish additional, pseudouridylation-independent base-pairing interactions with any complementary sequences on the pre-rRNA and some of these interactions may be biologically functional by preventing mispairing at these interaction sites. Moreover, orphan H/ACA snoRNPs lacking predicted target Ψs could also function in ribosome biogenesis through formation of non-cognate pre-rRNA interactions. Based on our work on SNORA55, we suggest that H/ACA snoRNPs may play a far more complex role in ribosome biogenesis via RNA-RNA base-pairing than anticipated before.

## MATERIALS AND METHODS

### General procedures

Standard laboratory procedures were used to manipulate DNA, RNA and oligodeoxynucleotides. Unless stated otherwise, DNA and RNA modification enzymes were obtained from Promega and oligodeoxynucleotides were from Eurofins Genomics. Human HAP1 cells were purchased from Horizon Discovery, and were cultured in Iscove’s Modified Dulbecco’s Medium (GIBCO) supplemented with 10% fetal calf serum (GIBCO), 100 U/mL penicillin (Sigma) and 1 mM sodium pyruvate (GIBCO).

### Plasmids construction

Human *SNORA55* gene was PCR-amplified using HAP1 genomic DNA as template and primers specific for the 5’- and 3’-terminal regions of SNORA55 encompassing the ClaI or XhoI restriction sites (forward primer 5’-ATAATCGATAAGCACTGGAGTCTGGAGAGG-3’; reverse primer 5’-ATACTCGAGGAAGTTCCCAAGCCCACCTCC-3’). The resulting *SNORA55*-containing DNA fragment was inserted into the ClaI and XhoI sites of the pBST vector and as well as into the pCMV/globin expression vector (67). The *SNORA55* gene together with its host globin gene fragment was PCR-amplified using the pCMV/globin expression plasmid as a template and inserted into the EcoRI and NotI sites of the pIRESpuro2 expression plasmid (Addgene). Mutant *SNORA55* genes were generated by the megaprimer PCR amplification approach using appropriately designed mutagenic internal oligonucleotide primers and wild-type *SNORA55* gene-containing recombinant pBST plasmid as template. The identity of all expression constructs was verified by sequence analysis.

### CRISPR-Cas9 genome editing and cell line generation

Synthetic double-stranded DNAs encoding for desired sgRNAs were generated by alignment and insertion of appropriately designed oligodeoxynucleotides into the BbsI site of pSpCas9(BB)-2A-Puro (PX459) V2.0 (Addgene) by overnight incubation with T4 DNA ligase. SNORD55-KO cell lines were generated by transfection of HAP1 cells with the obtained vectors expressing appropriate sgRNAs using electroporation with Gene Pulser (Bio-Rad, Richmond, CA) at settings 270V and 950 μF. The knock-out phenotype of the selected cells was confirmed by genomic PCR and RNase protection analysis. Oligonucleotide PCR primers used for genomic and RT-PCRs were F1 (5’- GAACTTGGATGACACTATTGATGATG-3’), R1 (5’-CCATCCCCATGTAGTCAGCATTCTC-3’) and R2 (5’-GGTCAGGTGAGCCTTTCTCTCTTC-3’). Single cell-derived clonal cell lines transfected with expression vectors were generated in the presence of 1.5 µg/ml of puromycin.

### RNA purification and analyses

Total cellular RNA from human HAP1 cells was isolated by the guanidine thiocyanate-phenol-chloroform extraction method and accumulation of wild-type and mutant SNORA55 RNAs was measured by RNase A/T1 protection analysis as described previously (68). To generate sequence-specific RNA probes, pBST-SNORA55 recombinant plasmids carrying wild-type or mutant *SNORA55* genes were linearized by ClaI digestion and used as templates for synthesis of internally-labeled antisense RNA probes with T3 RNA polymerase. Before utilization, probe RNAs were purified by electrophoresis on a 6% denaturing gel. To determine the state of 18S rRNA pseudouridylation, cellular RNAs were reacted with N-cyclohexyl-N’-(2-morpholinoethyl)-carbodiimide methyl-p-toluenesulfonate (CMC) (Sigma-Aldrich) and subjected to primer extension analysis (40,68). The 5’ hydroxyl termini of oligonucleotide primers used for pseudouridylation mapping of 18S/Ψ36 (5’-GTACCGGCCGTGCGTACTTAGAC-3’), 18S/Ψ681 (5’-GGTGGCTCGCCTCGCGGCGGAC-3’) or for probing in northern blot analysis of 5’ITS1 (5’-CCTCGCCCTCCGGGCTCCGTTAATGATC-3’), ITS2 (5’-CTGCGAGGGAACCCCCAGCCGCGCA-3’ and 5’-GCGCGACGGC GGACGACACCGCGGCGTC-3’), 18S (5’-CGGAACTACGACGGTATCTG-3’), 28S (5’-AACGATCAGAGTAGTGGTATTTCACC-3’) and 5.8S rRNAs (5’-AGACAGGCGTAGCCCCGGGAGGAA-3’) were labelled with T4 polynucleotide kinase in the presence of [γ-^32^P]-ATP. For northern blotting of mature and precursor rRNAs, total cellular RNAs corresponding to 2 x 10^5^ and 10^6^ exponentially growing HAP1 cells, respectively, were size fractionated on a 1.2% agarose gel. RNAs were transferred by capillary blotting onto Hybond-N+ nylon membrane (GE Healthcare). The membranes were probed with terminally-labeled oligonucleotides as listed above. Radioactive signals were revealed with intensifying screens scanned by Typhoon Trio PhosphoImager (GE Healthcare). Band intensities were quantified with the ImageQuantTL software.

### *In vivo* psoralen crosslinking of SNORA55, NGS sequencing and data set analysis

About 760 million HAP1 cells were divided into 38 batches which were separately incubated in 600 µl of Saline solution containing 10 mM Tris-HCl pH 7.5, 150 mM NaCl and 0.5 mg/ml 4′-aminomethyltrioxsalen hydrochloride (Sigma-Aldrich) and irradiated with 365 nm UV light at 1 cm distance from a 5W BLE-50H tube for 30 min. In a control experiment, the same number of cells were incubated and UV irradiated in Saline solution lacking psoralen. The irradiated cells were collected and cellular RNA was prepared by the guanidium-thiocyanate phenol/chloroform extraction procedure (68). From the 760 million psoralen-treated cells we obtained 5,8 mg cellular RNA, while the control cells yielded 3,4 mg RNA. From the obtained total RNAs, SNORA55 was affinity-selected by using specifically designed magnetic beads (MagIC Beads, ElementZero Biolabs) saturated with a mixture of covalently bound antisense oligonucleotides complementary to SNORA55. The RNA samples were mixed with 9 volumes of MagIC buffer according to the manufacturer’s instructions, and incubated with the SNORA55-specific MagIC beads for 30 min at 40 °C. For optimal saturation, we used 10 µg of RNA for 1 µl of MagIC beads. Unbound RNAs were eliminated by washing the beads three times with MagIC buffer. Elution of selected SNORA55 was achieved by a brief incubation of the beads at 92 °C. At the end of the purification, we recovered about 20% of total cellular SNORA55 in 188 µl of elution buffer.

The affinity-selected RNA was partially digested by adding 0.25 volume of 5 x S1 nuclease buffer and 1 U of S1 Nuclease (Thermo Scientific), and incubated at 37°C for 5 min. The S1 digestion was arrested by phenol/chloroform extraction and RNA was recovered with ethanol precipitation using glycogen as a carrier. RNA was dissolved in 780 µl water, completed with 100 µl 10 x T4 RNA ligation buffer and denatured by incubation at 100 °C for 2 min. After chilling on ice, the reaction mixture was supplemented with 100 µl of 10 mM ATP, 10 µl RNasin (40 u/µl) and 10 µl (10 units/µl) of T4 RNA ligase I (New England Biolabs). Ligation was performed overnight at 16 °C.

The crosslink was reversed by incubating the RNA on ice under 256 nm UV light twice for 5 min. RNA was collected by phenol-extraction and ethanol precipitation using glycogen. cDNA was prepared using the Small RNA-Seq Library Prep Kit (Lexogen) according to the manufacturer’s protocol adapted to RNA samples of 1-100 ng. cDNA molecules longer than 120 nt were selected on a 6% non-denaturing acrylamide gel. For each sample, about 60 ng of gel-purified cDNA was sequenced on an Illumina NGS platform. Sequencing adapters from raw reads were trimmed with TrimGalore (v0.6.0). Forward and reverse reads were merged with vsearch (v2.14.1). Deduplication of reads, alignment to SNORA55 and 47S pre-rRNA sequences (RNACentral, URS000027BAE7_9606 and URS0000ABD7E8_9606) and extraction of chimeric reads were achieved with the ChiRA workflow (v1.4.3) (43).

Detection of chimeric reads in HAP1 cells after psoralen crosslinking and affinity selection of SNORA55 were achieved by RT-qPCR using GoScript Reverse Transcriptase, Random Primers (Promega) and iQ SYBR Green Supermix (Bio-Rad) with specific oligonucleotide PCR primers: 167396 (5’-CATTTGTCTTGGGGCCTGTC-3’ and 5’-ACCAACTAAGAACGGCCATGC-3’); 98401 (5’-AGCCACCCGAGATTGAGC-3’ and 5’-AATGTGGCAGAGCTGTAGAG-3’); 372294 (5’-TCTTGGGGCCTGTCTCTAC-3’ and 5’-CCGCTAAGAGTCGTACGAAATG-3’); 94942 (5’-AGCACCTGAATCTTTCCCATTC-3’ and 5’-CCGCTAAGAGTCGTACGAG-3’); 235837 (5’-GAGCACCTGAATCTTTAAAAGGTG-3’ and 5’-TGGCCACCGTCCTGCTG-3’); SNORA55 (5’-GTGCCGGTGTGGGGACAGA-3’ and 5’-TGTGGCAGAGTTGTAGAGACA G-3’). Quantification of PCR products was performed with the CFX Maestro software.

### Polysome profiling assay

About 10^7^ exponentially growing HAP1 cells expressing or lacking wild-type and mutant SNORA55 RNAs were incubated with 100 µg/ml cycloheximide for 20 min before being harvested and washed in PBS supplemented with 100 µg/ml cycloheximide. Cells were resuspended in 1 ml of Hypotonic buffer containing 10 mM Hepes-HCl, pH 7.9, 10 mM KCl, 1.5 mM MgCl_2_, 0.5 mM DDT, 100 µg/ml cycloheximide. After 10 minutes of incubation on ice, swollen cells were lysed in a Dounce homogenizer with 20 strokes using pestle B. Nuclei and large cell debris were removed by centrifugation at 600 x g for 5 min at 4 °C, and the supernatant was further clarified with two subsequent centrifugation steps at 12,000 x g for 5 min. The protein contents of the cytoplasmic extracts were measured by the Bradford method. Extract samples containing 0.7 mg protein were loaded onto 10%-50% sucrose gradients made in Hypotonic buffer, and centrifuged in a SW41 swing-out rotor at 39,000 rpm for 150 min before monitoring their UV absorbance profiles at 260 nm with an ISCO UA-6 gradient collector.

### Detection of nascent protein synthesis

Cell culture media of about 1 million of exponentially growing cells were supplemented with 50 µM Click-iT® homopropargylglycine (Invitrogen) and incubated for 1 hour before cells were harvested by trypsin dissociation. Cells were washed in PBS, fixed with 4% paraformaldehyde in PBS for 15 min, permeabilized with PBS supplemented with 0.25% Triton X-100 for 15 min, and washed twice with in PBS containing 3% bovine serum albumin (BSA). Alexa Fluor 488 Azide (Invitrogen) was selectively ligated to homopropargylglycine incorporated into nascent proteins using the Click-iT™ Cell Reaction Buffer Kit (Invitrogen) according to the manufacturer’s instructions. After ligation for 30 min, the excess of Alexa Fluor 488 Azide was removed by washing with PBS containing 3% BSA. The cellular fluorescence was measured by flow cytometry on a CytoFLEX S Flow Cytometer (Beckman Coulter) using the CytExpert 2.6 software.

### Statistical analysis and preparation of figures

We used R (4.5.2) within RStudio (2024.12.1) for statistical analyses and preparation of figures.

## DATA AVAILABILITY

The raw sequencing data and the data tables obtained after the ChiRA analysis supporting the conclusions of this article have been deposited in the ArrayExpress data collection under the accession identifier E-MTAB-16639.

## ACKNOWLEDGMENTS

We thank Dr. Karol Rogowski and Dr. John Moura (ElementZero Biolabs) for the design and production of MagIC beads. We thank Dr Marie-Francoise O’Donohue (CBI, Toulouse) for providing us with oligonucleotide probes for northern blot analysis. We are indebted to Dr Anthony Henras (CBI, Toulouse) for his advices on sucrose gradient experiments.

## AUTHOR CONTRIBUTIONS

T.K. conceived the research idea, D.M., B.E.J. and A.K. designed and carried out experiments and analyzed results. B.E.J and T.K. wrote the manuscript.

## CONFLICT OF INTEREST

The authors declare that they have no conflict of interest.

## FUNDING

Our research was supported by grants from l’Agence National de la Recherche (ANR-18-CE12-0008 and ANR-22-CE12-0020) and INSERM Plan Cancer.

## Notes

### Competing Interest Statement

The authors have declared no competing interest.

## REFERENCES

1. Baßler, J. and Hurt, E. (2019) Eukaryotic Ribosome Assembly. Annual review of biochemistry, 88, 281–306.

2. Taoka, M., Nobe, Y., Yamaki, Y., Sato, K., Ishikawa, H., Izumikawa, K., Yamauchi, Y., Hirota, K., Nakayama, H., Takahashi, N. et al. (2018) Landscape of the complete RNA chemical modifications in the human 80S ribosome. Nucleic Acids Res, 46, 9289–9298.

3. Henras, A.K., Plisson-Chastang, C., O’Donohue, M.F., Chakraborty, A. and Gleizes, P.E. (2015) An overview of pre-ribosomal RNA processing in eukaryotes. Wiley Interdiscip Rev RNA, 6, 225–242.

4. Mullineux, S.T. and Lafontaine, D.L. (2012) Mapping the cleavage sites on mammalian pre-rRNAs: where do we stand? Biochimie, 94, 1521–1532.

5. Aubert, M., O’Donohue, M.F., Lebaron, S. and Gleizes, P.E. (2018) Pre-Ribosomal RNA Processing in Human Cells: From Mechanisms to Congenital Diseases. Biomolecules, 8.

6. Kiss, T. (2002) Small nucleolar RNAs: an abundant group of noncoding RNAs with diverse cellular functions. Cell, 109, 145–148.

7. Watkins, N.J. and Bohnsack, M.T. (2012) The box C/D and H/ACA snoRNPs: key players in the modification, processing and the dynamic folding of ribosomal RNA. Wiley Interdiscip Rev RNA, 3, 397–414.

8. Liang, B., Zhou, J., Kahen, E., Terns, R.M., Terns, M.P. and Li, H. (2009) Structure of a functional ribonucleoprotein pseudouridine synthase bound to a substrate RNA. Nat Struct Mol Biol, 16, 740–746.

9. Lin, J., Lai, S., Jia, R., Xu, A., Zhang, L., Lu, J. and Ye, K. (2011) Structural basis for site-specific ribose methylation by box C/D RNA protein complexes. Nature, 469, 559–563.

10. Balakin, A.G., Smith, L. and Fournier, M.J. (1996) The RNA world of the nucleolus: two major families of small RNAs defined by different box elements with related functions. Cell, 86, 823–834.

11. Ganot, P., Caizergues-Ferrer, M. and Kiss, T. (1997) The family of box ACA small nucleolar RNAs is defined by an evolutionarily conserved secondary structure and ubiquitous sequence elements essential for RNA accumulation. Genes Dev, 11, 941–956.

12. Kiss, T., Bortolin, M.L. and Filipowicz, W. (1996) Characterization of the intron-encoded U19 RNA, a new mammalian small nucleolar RNA that is not associated with fibrillarin. Mol Cell Biol, 16, 1391–1400.

13. Ganot, P., Bortolin, M.L. and Kiss, T. (1997) Site-specific pseudouridine formation in preribosomal RNA is guided by small nucleolar RNAs. Cell, 89, 799–809.

14. Baudin-Baillieu, A., Fabret, C., Liang, X.H., Piekna-Przybylska, D., Fournier, M.J. and Rousset, J.P. (2009) Nucleotide modifications in three functionally important regions of the Saccharomyces cerevisiae ribosome affect translation accuracy. Nucleic Acids Res, 37, 7665–7677.

15. King, T.H., Liu, B., McCully, R.R. and Fournier, M.J. (2003) Ribosome structure and activity are altered in cells lacking snoRNPs that form pseudouridines in the peptidyl transferase center. Mol Cell, 11, 425–435.

16. Liang, X.H., Liu, Q. and Fournier, M.J. (2007) rRNA modifications in an intersubunit bridge of the ribosome strongly affect both ribosome biogenesis and activity. Mol Cell, 28, 965–977.

17. Piekna-Przybylska, D., Przybylski, P., Baudin-Baillieu, A., Rousset, J.P. and Fournier, M.J. (2008) Ribosome performance is enhanced by a rich cluster of pseudouridines in the A-site finger region of the large subunit. The Journal of biological chemistry, 283, 26026–26036.

18. Jack, K., Bellodi, C., Landry, D.M., Niederer, R.O., Meskauskas, A., Musalgaonkar, S., Kopmar, N., Krasnykh, O., Dean, A.M., Thompson, S.R. et al. (2011) rRNA pseudouridylation defects affect ribosomal ligand binding and translational fidelity from yeast to human cells. Mol Cell, 44, 660–666.

19. Lebaron, S., Schneider, C., van Nues, R.W., Swiatkowska, A., Walsh, D., Böttcher, B., Granneman, S., Watkins, N.J. and Tollervey, D. (2012) Proofreading of pre-40S ribosome maturation by a translation initiation factor and 60S subunits. Nat Struct Mol Biol, 19, 744–753.

20. Liu, B. and Fournier, M.J. (2004) Interference probing of rRNA with snoRNPs: a novel approach for functional mapping of RNA in vivo. Rna, 10, 1130–1141.

21. Liu, B., Liang, X.H., Piekna-Przybylska, D., Liu, Q. and Fournier, M.J. (2008) Mis-targeted methylation in rRNA can severely impair ribosome synthesis and activity. RNA Biol, 5, 249–254.

22. Hughes, J.M. and Ares, M., Jr. (1991) Depletion of U3 small nucleolar RNA inhibits cleavage in the 5’ external transcribed spacer of yeast pre-ribosomal RNA and impairs formation of 18S ribosomal RNA. EMBO J, 10, 4231–4239.

23. Li, H.D., Zagorski, J. and Fournier, M.J. (1990) Depletion of U14 small nuclear RNA (snR128) disrupts production of 18S rRNA in Saccharomyces cerevisiae. Mol Cell Biol, 10, 1145–1152.

24. Savino, R. and Gerbi, S.A. (1990) In vivo disruption of Xenopus U3 snRNA affects ribosomal RNA processing. EMBO J, 9, 2299–2308.

25. Tycowski, K.T., Shu, M.D. and Steitz, J.A. (1994) Requirement for intron-encoded U22 small nucleolar RNA in 18S ribosomal RNA maturation. Science, 266, 1558–1561.

26. Peculis, B.A. and Steitz, J.A. (1993) Disruption of U8 nucleolar snRNA inhibits 5.8S and 28S rRNA processing in the Xenopus oocyte. Cell, 73, 1233–1245.

27. Bally, M., Hughes, J. and Cesareni, G. (1988) SnR30: a new, essential small nuclear RNA from Saccharomyces cerevisiae. Nucleic Acids Res, 16, 5291–5303.

28. Morrissey, J.P. and Tollervey, D. (1993) Yeast snR30 is a small nucleolar RNA required for 18S rRNA synthesis. Mol Cell Biol, 13, 2469–2477.

29. Tollervey, D. (1987) A yeast small nuclear RNA is required for normal processing of pre-ribosomal RNA. Embo j, 6, 4169–4175.

30. Atzorn, V., Fragapane, P. and Kiss, T. (2004) U17/snR30 is a ubiquitous snoRNA with two conserved sequence motifs essential for 18S rRNA production. Mol Cell Biol, 24, 1769–1778.

31. Fayet-Lebaron, E., Atzorn, V., Henry, Y. and Kiss, T. (2009) 18S rRNA processing requires base pairings of snR30 H/ACA snoRNA to eukaryote-specific 18S sequences. Embo j, 28, 1260–1270.

32. Martin, R., Hackert, P., Ruprecht, M., Simm, S., Brüning, L., Mirus, O., Sloan, K.E., Kudla, G., Schleiff, E. and Bohnsack, M.T. (2014) A pre-ribosomal RNA interaction network involving snoRNAs and the Rok1 helicase. Rna, 20, 1173–1182.

33. Fischer, P., Thoms, M., Lau, B., Denk, T., Kuvshinova, M., Berninghausen, O., Flemming, D., Hurt, E. and Beckmann, R. (2025) H/ACA snR30 snoRNP guides independent 18S rRNA subdomain formation. Nat Commun, 16, 4720.

34. Liang, X.H., Liu, Q., Liu, Q., King, T.H. and Fournier, M.J. (2010) Strong dependence between functional domains in a dual-function snoRNA infers coupling of rRNA processing and modification events. Nucleic Acids Res, 38, 3376–3387.

35. Kiss, A.M., Jady, B.E., Bertrand, E. and Kiss, T. (2004) Human box H/ACA pseudouridylation guide RNA machinery. Mol Cell Biol, 24, 5797–5807.

36. Schattner, P., Barberan-Soler, S. and Lowe, T.M. (2006) A computational screen for mammalian pseudouridylation guide H/ACA RNAs. RNA, 12, 15–25.

37. Crea, F., Quagliata, L., Michael, A., Liu, H.H., Frumento, P., Azad, A.A., Xue, H., Pikor, L., Watahiki, A., Morant, R. et al. (2016) Integrated analysis of the prostate cancer small-nucleolar transcriptome reveals SNORA55 as a driver of prostate cancer progression. Molecular oncology, 10, 693–703.

38. Jady, B.E., Ketele, A., Moulis, D. and Kiss, T. (2022) Guide RNA acrobatics: positioning consecutive uridines for pseudouridylation by H/ACA pseudouridylation loops with dual guide capacity. Genes Dev, 36, 70–83.

39. Vitali, P. and Kiss, T. (2019) Cooperative 2’-O-methylation of the wobble cytidine of human elongator tRNAMet(CAT) by a nucleolar and a Cajal body-specific box C/D RNP. Genes & development, 33, 741–746.

40. Bakin, A.V. and Ofengand, J. (1998) Mapping of pseudouridine residues in RNA to nucleotide resolution. Methods Mol Biol, 77, 297–309.

41. Kiss, A.M., Jady, B.E., Darzacq, X., Verheggen, C., Bertrand, E. and Kiss, T. (2002) A Cajal body-specific pseudouridylation guide RNA is composed of two box H/ACA snoRNA-like domains. Nucleic Acids Res, 30, 4643–4649.

42. Vitali, P., Royo, H., Seitz, H., Bachellerie, J.P., Huttenhofer, A. and Cavaille, J. (2003) Identification of 13 novel human modification guide RNAs. Nucleic Acids Res, 31, 6543–6551.

43. Videm, P., Kumar, A., Zharkov, O., Grüning, B.A. and Backofen, R. (2021) ChiRA: an integrated framework for chimeric read analysis from RNA-RNA interactome and RNA structurome data. Gigascience, 10.

44. Jorjani, H., Kehr, S., Jedlinski, D.J., Gumienny, R., Hertel, J., Stadler, P.F., Zavolan, M. and Gruber, A.R. (2016) An updated human snoRNAome. Nucleic Acids Res, 44, 5068–5082.

45. Kos, M. and Tollervey, D. (2010) Yeast pre-rRNA processing and modification occur cotranscriptionally. Mol Cell, 37, 809–820.

46. Sloan, K.E., Leisegang, M.S., Doebele, C., Ramirez, A.S., Simm, S., Safferthal, C., Kretschmer, J., Schorge, T., Markoutsa, S., Haag, S. et al. (2015) The association of late-acting snoRNPs with human pre-ribosomal complexes requires the RNA helicase DDX21. Nucleic Acids Res, 43, 553–564.

47. Rodgers, M.L. and Woodson, S.A. (2021) A roadmap for rRNA folding and assembly during transcription. Trends Biochem Sci, 46, 889–901.

48. Sloan, K.E., Warda, A.S., Sharma, S., Entian, K.D., Lafontaine, D.L.J. and Bohnsack, M.T. (2017) Tuning the ribosome: The influence of rRNA modification on eukaryotic ribosome biogenesis and function. RNA Biol, 14, 1138–1152.

49. Dudnakova, T., Dunn-Davies, H., Peters, R. and Tollervey, D. (2018) Mapping targets for small nucleolar RNAs in yeast. Wellcome Open Res, 3, 120.

50. Dunn-Davies, H., Dudnakova, T., Langhendries, J.L., Watkins, N., Lafontaine, D.L.J. and Tollervey, D. (2025) Systematic mapping of small nucleolar RNA interactions in human cells. RNA Biol, 22, 1–22.

51. Kudla, G., Granneman, S., Hahn, D., Beggs, J.D. and Tollervey, D. (2011) Cross-linking, ligation, and sequencing of hybrids reveals RNA-RNA interactions in yeast. Proc Natl Acad Sci U S A, 108, 10010–10015.

52. 52. Song, Z., Bae, B., Schnabl, S., Yuan, F., De Zoysa, T., Akinyi, M.V., Le Roux, C.A., Choquet, K., Whipple, A.J. and Van Nostrand, E.L. (2025) Mapping snoRNA-target RNA interactions in an RNA-binding protein-dependent manner with chimeric eCLIP. Genome Biol, 26, 39.

53. Lu, Z., Zhang, Q.C., Lee, B., Flynn, R.A., Smith, M.A., Robinson, J.T., Davidovich, C., Gooding, A.R., Goodrich, K.J., Mattick, J.S. et al. (2016) RNA Duplex Map in Living Cells Reveals Higher-Order Transcriptome Structure. Cell, 165, 1267–1279.

54. Sharma, E., Sterne-Weiler, T., O’Hanlon, D. and Blencowe, B.J. (2016) Global Mapping of Human RNA-RNA Interactions. Mol Cell, 62, 618–626.

55. Aw, J.G.A., Shen, Y., Nagarajan, N. and Wan, Y. (2017) Mapping RNA-RNA Interactions Globally Using Biotinylated Psoralen. J Vis Exp.

56. Ziv, O., Gabryelska, M.M., Lun, A.T.L., Gebert, L.F.R., Sheu-Gruttadauria, J., Meredith, L.W., Liu, Z.Y., Kwok, C.K., Qin, C.F., MacRae, I.J. et al. (2018) COMRADES determines in vivo RNA structures and interactions. Nat Methods, 15, 785–788.

57. Wang, P., Yang, L., Gao, Y.Q. and Zhao, X.S. (2015) Accurate placement of substrate RNA by Gar1 in H/ACA RNA-guided pseudouridylation. Nucleic Acids Res, 43, 7207–7216.

58. Bohnsack, M.T., Kos, M. and Tollervey, D. (2008) Quantitative analysis of snoRNA association with pre-ribosomes and release of snR30 by Rok1 helicase. EMBO Rep, 9, 1230–1236.

59. Liu, B., Wu, T., Miao, B.A., Ji, F., Liu, S., Wang, P., Zhao, Y., Zhong, Y., Sundaram, A., Zeng, T.B. et al. (2025) snoRNA-facilitated protein secretion revealed by transcriptome-wide snoRNA target identification. Cell, 188, 465–483 e422.

60. Kelly, E.K., Czekay, D.P. and Kothe, U. (2019) Base-pairing interactions between substrate RNA and H/ACA guide RNA modulate the kinetics of pseudouridylation, but not the affinity of substrate binding by H/ACA small nucleolar ribonucleoproteins. RNA, 25, 1393–1404.

61. Huang, H. and Karbstein, K. (2021) Assembly factors chaperone ribosomal RNA folding by isolating helical junctions that are prone to misfolding. Proc Natl Acad Sci U S A, 118.

62. Lau, B., Beine-Golovchuk, O., Kornprobst, M., Cheng, J., Kressler, D., Jady, B., Kiss, T., Beckmann, R. and Hurt, E. (2022) Cms1 coordinates stepwise local 90S pre-ribosome assembly with timely snR83 release. Cell Rep, 41, 111684.

63. Fan, Z., Liu, W., Gao, Z., Liu, Y., Hai, H. and Lv, Z. (2025) CMSS1: A RNA binding protein with pivotal roles in non-small cell lung cancer progression and prognosis. BMC Cancer, 25, 688.

64. Xie, Y., Luo, X., He, H., Pan, T. and He, Y. (2021) Identification of an individualized RNA binding protein-based prognostic signature for diffuse large B-cell lymphoma. Cancer Med, 10, 2703–2713.

65. Chen, C., Wang, C., Liu, W., Chen, J., Chen, L., Luo, X. and Wu, J. (2024) Prognostic value and gene regulatory network of CMSS1 in hepatocellular carcinoma. Cancer Biomark, 39, 361–370.

66. Hwang, S.P. and Denicourt, C. (2024) The impact of ribosome biogenesis in cancer: from proliferation to metastasis. NAR Cancer, 6, zcae017.

67. Darzacq, X., Jady, B.E., Verheggen, C., Kiss, A.M., Bertrand, E. and Kiss, T. (2002) Cajal body-specific small nuclear RNAs: a novel class of 2’-O-methylation and pseudouridylation guide RNAs. EMBO J, 21, 2746–2756.

68. Kiss, T. and Jady, B.E. (2004) Functional characterization of 2’-O-methylation and pseudouridylation guide RNAs. Methods Mol Biol, 265, 393–408.

69. McCann, H.M., Meade, C.D., Banerjee, B., Penev, P.I., Dean Williams, L. and Petrov, A.S. (2024) RiboVision2: A Web Server for Advanced Visualization of Ribosomal RNAs. J Mol Biol, 436, 168556.

